# From Peptide to Peptibody: Fully Proteinogenic Compstatin Analogs Enable Strategies for Fusion Protein Design

**DOI:** 10.64898/2026.12.21.775797

**Authors:** Florian D. Meyer, Stephanie A. Vogt, Said Rabbani, John D. Lambris, Alexander J. Lander, Daniel Ricklin

**Author notes:** **Corresponding authors** Daniel Ricklin – Department of Pharmaceutical Sciences, University of Basel, 4056 Basel, Switzerland., Alexander J. Lander – Department of Pharmaceutical Sciences, University of Basel, 4056 Basel, Switzerland. Stephanie Anita Vogt – Department of Chemistry and Applied Biosciences, Institute for Pharmaceutical Sciences, ETH Zurich, 8093 Zurich, Switzerland. These authors contribute equally (Florian D. Meyer, Stephanie A. Vogt).

## Abstract

Compstatins, macrocyclic peptide inhibitors of the complement system, remain the only C3-targeted therapeutic class to have reached clinical use to date. Analog Cp05, the active principle of the approved drug pegcetacoplan, is used as bivalent construct with a central 40-kDa PEG linker to reduce renal clearance. While improving half-life, the construct also results in disadvantages regarding production, administration, and potential PEG-related adverse events. Advances in biotechnological drug design offer a plethora of alternative strategies for extending peptide half-life, but their application to the compstatin class has hitherto been restricted, as potent compstatin analogs feature non-canonical amino acids. In this work, we developed a new compstatin analog, Cp45, derived from the first-generation compound Cp01 with two key substitutions, i.e., Ile1Trp and Val3Ile. This dual modification yielded subnanomolar binding affinity (*K*_D_ = 800 pM), while maintaining a proteinogenic amino acid composition, thus opening a critical doorway to recombinant applications. Here, we demonstrate this advantage by developing a compstatin-based fusion protein — a chimeric peptibody combining the crystallizable fragment (Fc) of an antibody with two copies of Cp45. The resulting Cp45-Fc chimera featured inhibitory potency and target affinity comparable to pegcetacoplan, thereby offering a promising platform to improve pharmacokinetic properties, solubility, and manufacturability of compstatin-based therapeutics. With ~2000-fold affinity enhancement when compared to the initial phage display-derived peptide, the development of Cp45 illustrates the significant opportunities for peptide optimization within the proteinogenic space to facilitate recombinant applications.

---

Compstatins are disulfide macrocyclic peptides that specifically bind to and inhibit complement component C3, thereby serving as potent inhibitors of the complement system.^1^ Originating from an academic screening campaign *via* phage-displayed peptide libraries,^2^ three decades of optimization have translated to both a first-in-class approved drug, pegcetacoplan,^3–5^ and a clinical candidate, AMY-101, that completed phase 2a trials.^6–8^ However, translation to the clinic has largely been centered on the use of non-proteinogenic amino acids and chemical peptide modification,^9–15^ thus thwarting opportunities to employ biotechnological approaches.

Whereas initial lead development after the *de novo* discovery of compstatin relied on proteinogenic amino acid substitutions, affording analog Cp01,^15^ subsequent optimization efforts heavily relied on introducing non-canonical residues; for example, replacing Trp4 with ^1-Methyl^Trp4 yielded analog Cp05 as lead compound with low-nanomolar target affinity.^9^ Licensing of Cp05 enabled the development of pegcetacoplan, which is approved for three complement-driven indications.^3–5^ Owing to the central intervention point at the C3 level, pegcetacoplan and other compstatin-class peptides effectively suppress complement’s primary effector functions, including phagocytosis, cell lysis, and inflammation, thus rendering C3 inhibition an attractive and broadly applicable therapeutic strategy.^16^ Despite this versatility, intrinsic limitations of peptide drugs in general, and pegcetacoplan in particular, have impacted expansion of indication and class members. Given the rapid *in vivo* elimination of small peptide drugs,^17^ pegcetacoplan features 2 Cp05 analogs linked *via* a 40 kDa polyethylene glycol (PEG) moiety to enhance the pharmacokinetic (PK) properties.^18^ While effective in extending the plasma half-life, PEGylation poses challenges regarding manufacturability, cost, and drug administration.^19–21^ Although pegcetacoplan is generally considered safe,^3, 5, 22^ PEGylated drugs in general have been associated with tissue accumulation and immunogenicity.^23, 24^

To circumvent the need for PEGylation, subsequent development of the compstatin focused on designing analogs featuring strong target binding. Introducing another three non-proteinogenic residues into the Cp05 scaffold yielded analog Cp40,^13^ which forms the basis for clinical candidate AMY-101.^6–8^ Rather than restricting renal filtration through bulky PEGylation, Cp40 achieves extended circulatory half-life owing to its long target residence on the abundant target C3 (1-2 g/L in blood plasma).^13^ Notwithstanding their delayed elimination and potential benefits regarding distribution or safety, compstatin analogs without PK-enhancing moieties will likely require frequent maintenance dosing. Numerous PK-enhancing strategies have emerged for peptide and protein drugs, ^25, 26^ some of which had been applied to the compstatin class. Alongside extending target residence,^27^ this included employing human serum albumin (HSA)-binding moieties^28, 29^ and alternative PEGylation strategies.^11, 12^ However, such efforts did not confer sufficient benefit to justify tradeoffs concerning solubility and/or production complexity. The development of complement C3 inhibitors with favorable PK properties and dosing regimen thus remains a clinical need.^30^

Since clinically relevant compstatin analogs contain non-proteinogenic amino acids, some clinically successful PK modulation strategies relying on recombinant production could not be explored for the compstatin class.^25, 26^ For instance, fusion of therapeutic peptides with proteins not only enables eco-friendly production but also affords biocompatible solutions to alter PK profiles.^31, 32^ Two notable examples include fusion to HSA, employed in albiglutide,^33, 34^ or to the fragment crystallizable region (Fc) of IgG antibodies, employed in romiplostim and dulaglutide.^35, 36^ Both approaches use a two-pronged strategy to enhance PK properties: they increase the hydrodynamic radius to reduce renal filtration, and impair intracellular degradation *via* neonatal Fc-receptor (FcRn) recycling.^37, 38^ Employing such strategies to compstatins may unlock new avenues for long-acting C3 inhibitors, but requires a replacement of non-proteinogenic residues while maintaining affinity.

To achieve this goal, this work revisits the structure-activity-relationship (SAR) of compstatins, focusing purely on proteinogenic amino acid compositions. By employing both known and novel combinations of residue substitutions, we identified a new analog, termed Cp45, that features picomolar target affinity and nanomolar inhibitory potency comparable to that of clinical candidate, Cp40, which contains four non-proteinogenic amino acids. To demonstrate the potential of the fully-proteinogenic Cp45 for biotechnological production, we designed fusion proteins with IgG-Fc domains, also known as peptibodies.^38^ Intriguingly, the Cp45 peptibody showed comparable performance to that of pegcetacoplan *in vitro*. Thereby, we demonstrate for the first time that optimized proteinogenic compstatin sequences enable the generation of fusion proteins that potently inhibit complement activation, which may afford new options for C3 inhibitors with tailored PK profiles and eco-friendly bioproduction.

## Results and Discussion

### Synergistic substitutions yield proteinogenic compstatins with sub-nanomolar target affinity

To arrive at proteinogenic compstatin analogs suitable for biotechnological applications, we revisited previous SAR studies spanning 3 decades.^1^ Following the discovery of the original compstatin peptide that bound to C3 with an affinity (*K*_D_) of 1.6 µM,^2^ alanine scanning identified key residues that guided the design of Cp01 (**Fig. 1A**).^15^ While its improved affinity (*K*_D_ ~230 nM) enabled functional studies, the PK/PD profile of the proteinogenic Cp01 was suboptimal for clinical development. Subsequent enhancement steps were almost exclusively achieved by introducing non-proteinogenic amino acids. Though suggested earlier,^39^ it was only recently shown experimentally that substituting Val3 with Ile (Cp01-V3I) improved target affinity 10-fold and inhibitory activity up to 40-fold, a substantial gain from a single conservative amino acid replacement (**Fig. 1A**).^27^ These findings inspired the design of Cp50, proposed for therapies with vector-based delivery systems.^40^ Cp50 incorporates beneficial features of Cp40 while maintaining a proteinogenic composition, including L-Tyr as alternative *N*-terminal capping residue,^41^ Ile replacing Thr13,^14^ and an added tri-Lys tail (**Fig. 1A**).^11^ To obtain comparable potency and affinity values in the same assay systems, we prepared the currently known proteinogenic analogs Cp01, Cp01-V3I, and Cp50. Functional inhibition of the complement system’s classical pathway was measured in diluted normal human serum (NHS) using an established enzyme-linked immunosorbent assay (ELISA) (**Fig. 1B** and **Table 1**),^42^ while target interaction kinetics were assessed by surface plasmon resonance (SPR) using immobilized human C3b (**Table 1** and **Figs. S1-S6**), an endogenous C3 fragment and established target of compstatins.^27, 43^

**Figure 1.**
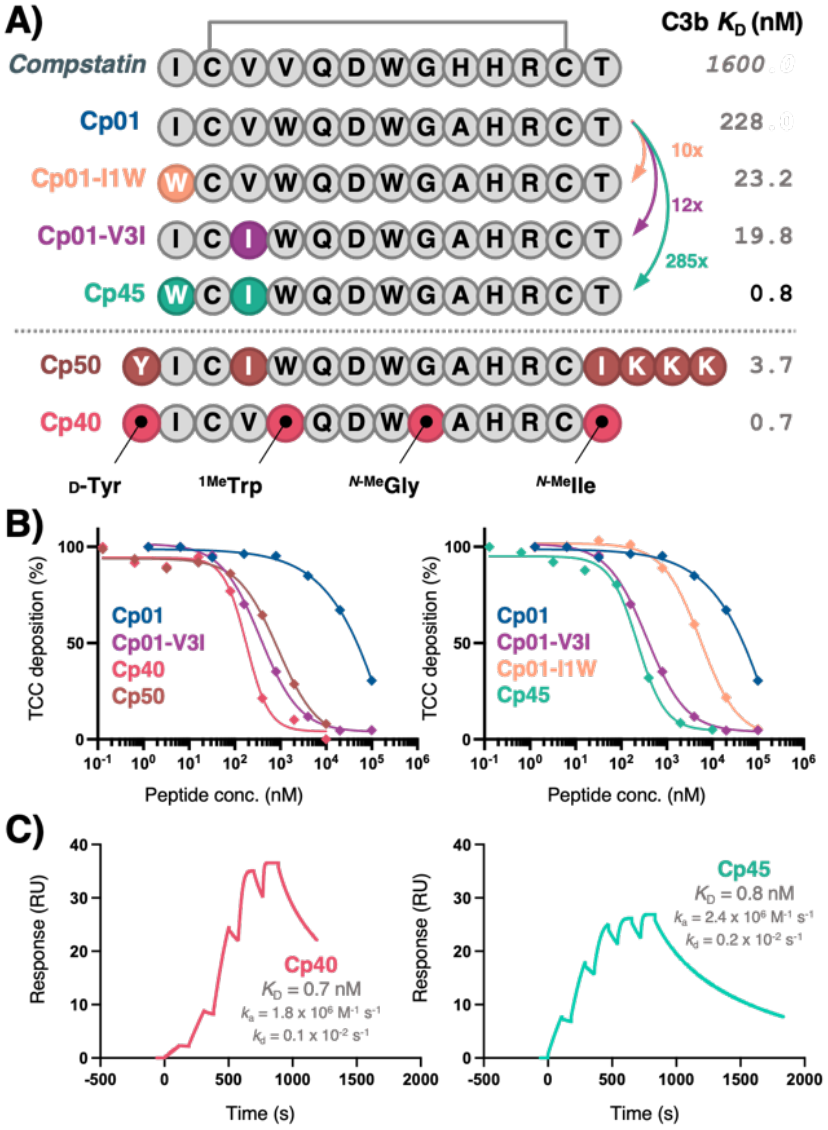
Comparison of proteinogenic compstatin analogs to Cp40. (A.) Peptide sequences of compstatin, its analogs entirely comprised of canonical amino acids, and Cp40 containing non-canonical amino acids. Listed target affinities were determined by SPR (Table 1), except for the original compstatin that was derived from literature.^2^ (**B**) Classical pathway ELISA evaluating the complement inhibition potency of both known (left) and new (right) compstatin analogs in comparison to Cp01. Assays were performed with 1% normal human serum and conducted in triplicate (IC_50_ values shown in Table 1), (**C**) SPR-based interaction studies comparing the binding of Cp40 (left) and Cp45 (right) to immobilized human C3b.

**Table 1:**
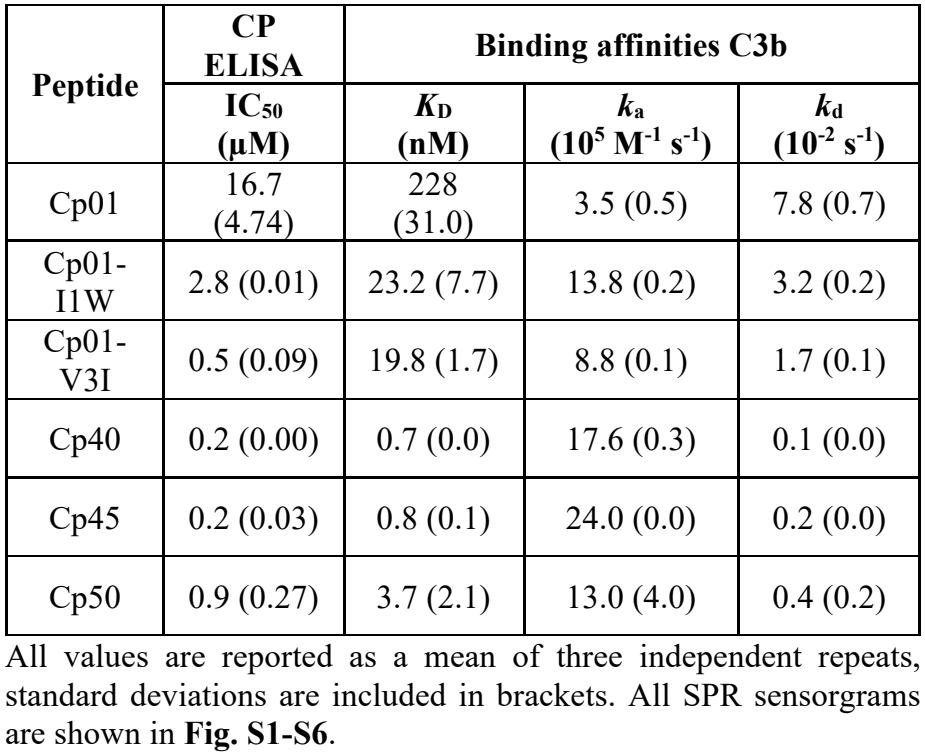
Comparison of proteinogenic compstatin analogs and Cp40 regarding classical pathway (CP) inhibition (ELISA; 1% NHS) and binding affinity to C3b (SPR).

When compared to Cp50, Cp01-V3I featured slightly improved inhibitory potency in the functional assay but, conversely, a 5-fold weaker C3b affinity determined by SPR (**Fig. 1B** and **Table 1**). Cp50’s better affinity was characterized by a slightly faster association rate (*k*_a_) but, mostly, a 4-fold slower dissociation rate (*k*_d_), indicating a more stable drug-target complex (**Table 1**). Inhibitory activity and binding affinity typically correlate well for compstatin analogs;^27^ the discrepancy observed here may be related to the high basicity of the Cp50 peptide, a phenomenon also observed in the corresponding tri-Lys-modified Cp40 analog.^11^ Nevertheless, neither Cp01-V3I or Cp50 reached inhibitory potencies comparable to that of Cp40, suggesting opportunities for further optimization of the proteinogenic analogs (**Fig. 1B** and **Table 1**).

When re-examining previous lead optimization studies, we noted that substituting Ile1 with Trp (I1W) in the non-proteinogenic analog Cp20 provided the same 5-fold affinity improvement as *N*-terminal addition of D-Tyr in Cp40.^13^ However, due to the low solubility of Cp20-I1W, Cp40 was prioritized as lead analog.^13^ The impact of Trp1 also agrees with earlier studies that emphasized the advantage of bulky amino acids at position 1.^13, 43^ In our SAR study, applying this substitution to Cp01 (analog Cp01-I1W) also resulted in improved performance in classical pathway ELISA and SPR when compared to Cp01, but not to the extent of the V3I modification (**Fig. 1B** and **Table 1**). We subsequently synthesized a peptide incorporating both modifications (I1W and V3I), termed Cp45 (**Fig. 1A**). Importantly, the double substitution resulted in not only additive, but synergistic effects. While the individual I1W and V3I substitutions boosted C3b affinity by 10- and 12-fold, respectively, double substitution led to a 285-fold affinity increase (**Table 1**). With a *K*_D_ of 800 pM, the proteinogenic Cp45 features sub-nanomolar target affinity comparable to that of Cp40 (K_D_ = 700 pM) (**Fig. 1C** and **Table 1**). A notable, yet less substantial, improvement from Cp01-V3I to Cp45 could also be detected regarding complement inhibition (**Fig. 1B**). While Cp40 and Cp45 impaired the classical pathway at equal activity (IC_50_ ~0.2 µM), we previously showed that Cp40 already reached the detection limit of this ELISA format.^27^

Thus, Cp45 represents the most potent compstatin analog composed entirely of proteinogenic amino acids, thereby opening opportunities for fusion protein applications. Importantly, the reduced solubility imparted by the I1W modification does not restrict its use in fusion constructs,^13^ as this would likely be compensated by the protein chimera.

### High-affinity proteinogenic compstatin analogs are crucial for the generation of functional peptibodies

To investigate the application of proteinogenic compstatin sequences in recombinant systems, we opted to design peptibodies by fusing the macrocyclic peptides to the Fc part of IgG immunoglobulins (*i*.*e*., hinge region plus CH2 and CH3 domains).^38^ We thereby aimed to establish a versatile PK-enhancement platform as alternative to PEGylation. Starting with known analogs, Cp01 and Cp01-V3I, we initially optimized recombinant peptibody production in human embryonic kidney (HEK) 293F cells, a well-established mammalian expression system that enables high-yield peptibody expression in serum-free high-density cultures at consistent protein quality and scalability.^44, 45^ Genes encoding compstatin peptide sequences were cloned into a pFUSE-hIgG4-Fc2 vector, leading to a fusion with the human IgG4-Fc domain. In analogy to the clinically approved dulaglutide,^46^ the resulting IgG4 peptibody is expected to maintain size- and FcRn-mediated PK-enhancement while mitigating, in this case undesirable, immune activation (**Fig. 2B**).^47^ Following transient transfection, HEK293F cells efficiently secreted the Fc-fused peptibodies into the culture medium under serum-free conditions. Peptibodies were purified using protein-A affinity chromatography, yielding a soluble and stable product suitable for downstream functional characterization (**Fig. S7-S14)**. SDS-PAGE and western blot confirmed the presence of the fusion proteins with the predicted molecular weight, demonstrating correct expression and secretion (**Fig. 2C** and **S15-S22**).

**Figure 2.**
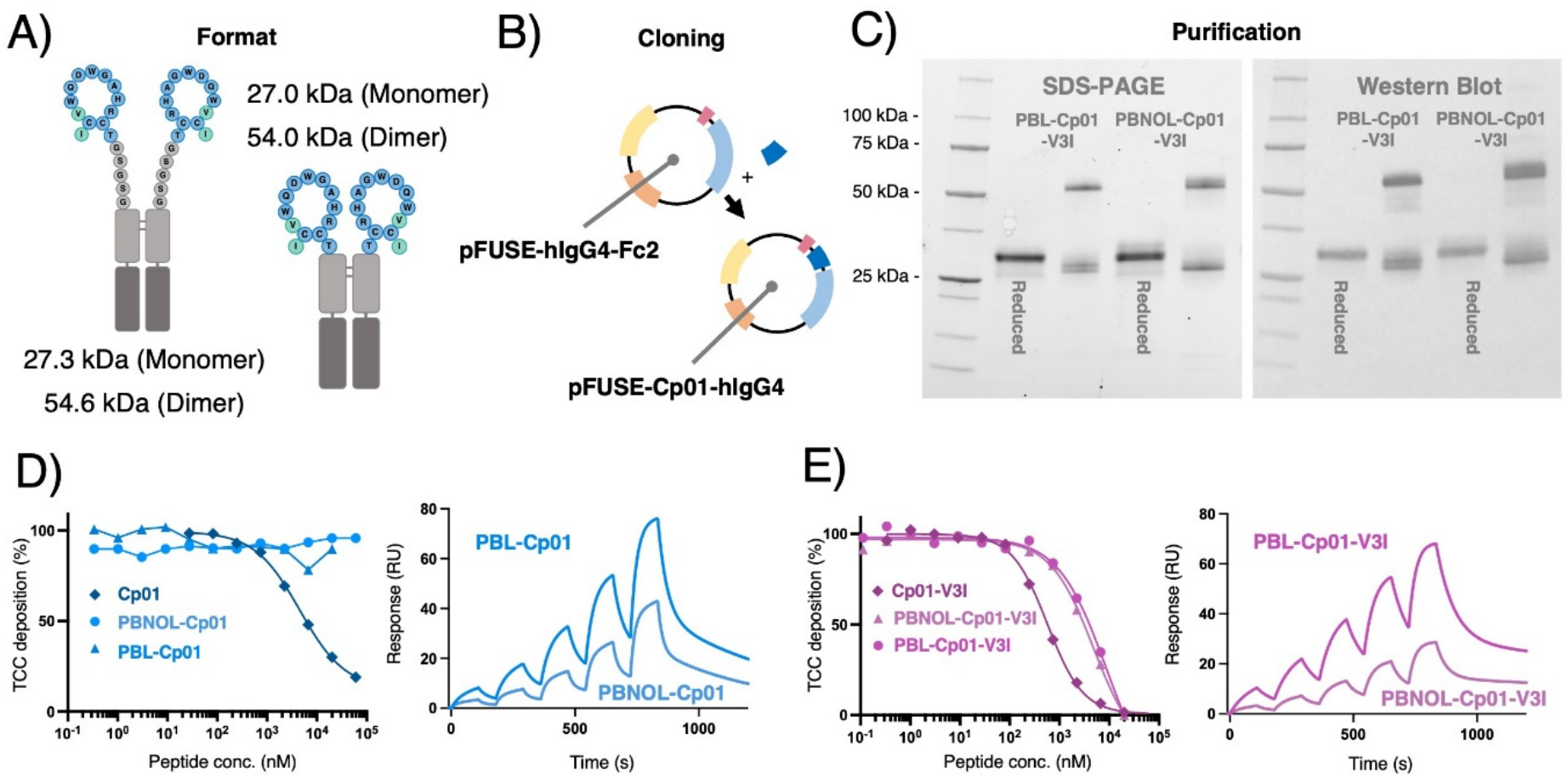
Design, cloning, purification, and analysis of compstatin peptibodies. (A.) Schematic representation of compstatin-peptibody formats designed for SAR studies, containing either no linker (peptibody no linker: PBNOL) or a flexible GSGSG linker (peptibody with linker: PBL). Variable amino acid positions in compstatin are highlighted in teal, and expected molecular masses are shown for each format. (**B**) Cloning strategy based on insertion of compstatin sequences into the pFUSE-hIgG4-Fc2 vector, resulting in *N*-terminal fusion of compstatin to the Fc part of IgG4. (**C**) Characterization of peptibodies after affinity purification from secreted protein fractions upon expression in HEK293F cells. SDS-PAGE analysis under reducing and non-reducing conditions showed expected molecular weights and confirmed the dimeric nature of the constructs. Western blot with an anti-human IgG antibody further confirmed the presence of an IgG-Fc segment. Representative images for Cp01-V3I peptibodies; the corresponding images for Cp01 peptibodies are shown in **Fig S15-S16. (D-E**) Complement inhibition (ELISA) and C3b binding (SPR) of the peptibodies, and ELISA of the free Cp01and Cp01-I3V. Raw fitted SPR sensorgrams are shown in **Fig S23-S26**.

To evaluate the impact of Fc fusion and linker properties on affinity and potency, initial peptibodies were designed to connect the Cp01 sequence with the IgG4-Fc segment either directly to the hinge region (no linker; PBNOL) or *via* a flexible GSGSG linker (PBL) (**Fig. 2A**). In contrast to the free Cp01 peptide (IC_50_ = 16.72 µM), neither Cp01-peptibody variant showed notable inhibitory activity in the CP ELISA (**Fig. 2D, left**). This lack of activity correlated with their low C3b binding affinities in the micromolar range. When compared to Cp01 (*K*_D_ = 0.2 µM), the affinity drop was less pronounced for the linker-containing PBL construct (9-fold; *K*_Dapp_ = 1.8 µM) than for the linker-less PBNOL analog (37-fold; *K*_Dapp_ = 7.5 µM) (**Fig. 2D, right**). Of note, kinetic data were fitted using a bivalent binding model, given the bivalent peptide presentation in the peptibodies; reported rate constants refer to the highest-contributing binding event only. Calculated affinities (*K*_Dapp_) are thus not fully comparable with *K*_D_ values of free peptides analyzed using 1:1 Langmuir binding models but still allow for effective comparison across different peptibody analogs (**Table 2**).

**Table 2.** Analysis of compstatin analogs fused to a IgG4-Fc segment (with and without linker). Inhibitory activity (CP ELISA, 1% NHS), and binding interaction profile for human C3b (SPR). IC_50_ values are reported as a mean and standard deviation of 3 independent replicates.

| **Compstatin construct<sup>1</sup>** | **CP ELISA** | **C3b Interaction (SPR)<sup>4</sup>** |  |  |
|  | **IC<sub>50</sub><br>(µM)** | ***K*<sub>Dapp</sub><br>(nM)** | ***k*<sub>a1</sub><br>(10<sup>3</sup> M<sup>-1</sup> s<sup>-1</sup>)** | ***k*<sub>d1</sub><br>(10<sup>-3</sup> s<sup>-1</sup>)** |
|---|---|---|---|---|
| PBL-Cp01 | N/A<sup>2</sup> | 1832.6 | 6.74 | 12.35 |
| PBNOL-Cp01 | N/A<sup>2</sup> | 7486.6 | 4.29 | 32.14 |
| PBL-Cp01-V3I | 7.80 (0.48) | 488.9 | 20.72 | 10.13 |
| PBNOL-Cp01-V3I | 4.99 (0.90) | 1198.4 | 14.72 | 17.64 |
| PBL-Cp01-I1W | N/A<sup>2</sup> | 3048.2 | 5.31 | 16.18 |
| PBL-Cp50 | N/M<sup>3</sup> | 205.9 | 16.96 | 3.49 |
| PBL-Cp45 | 1.06 (0.00) | 130.8 | 9.71 | 1.27 |
| PBNOL-Cp45 | 1.20 (0.05) | 25.8 | 29.40 | 0.76 |
| Pegcetacoplan | 1.41 (0.10) | 15.7 | 39.96 | 0.62 |

<sup>1</sup>PBL: peptibody containing linker; PBNOL: peptibody containing no linker. <sup>2</sup>N/A: no relevant inhibitory activity. <sup>3</sup>N/M not measured: low yield. <sup>4</sup>Kinetic parameters were obtained from fitting SPR data to a bivalent binding model (**Figs. S23-S31**), with kinetic parameters shown only for the first binding event (highest contribution) and used to derive apparent equilibrium dissociation constant (*K*<sub>Dapp</sub>).

In contrast to Cp01-based constructs, peptibodies featuring the beneficial V3I modification showed clear inhibitory activity in the CP ELISA (**Fig. 2E** and **Table 2**). Both PBL-Cp01-V3I (IC_50_ = 7.8 µM) and PBNOL-Cp01-V3I (IC_50_ = 5.0 µM) showed similar potencies that were weaker than those observed for the parental Cp01-V3I peptide (IC_50_ = 0.5 µM), but substantially stronger than free Cp01 (IC_50_ = 16.7 µM) (**Tables 1** and **2**). Our data therefore represent the first demonstration of compstatin-based Fc-fusion proteins with functional inhibitory activity. Fc-mediated dimerization of the peptibodies likely yields some degree of avidity,^38^ reflected by slower dissociation in SPR sensorgrams and fitting to a bivalent-analyte model. Such bivalent binding behavior, with increased affinity for surface deposited C3b over soluble C3, has previously been reported for pegcetacoplan.^43^ Despite their weaker affinity, peptibodies containing a flexible linker (PBL) exhibited a higher overall SPR response, implying that the linker may affect binding valency; a preference for monovalent interaction would lead to a higher theoretical R_max_. Surprisingly, the peptibody containing analog Cp01-I1W (PBL-Cp01-I1W) showed notably weaker binding to C3b (**Table 2** and **Fig. S27**), with no measurable inhibition in the *in-vitro* assay (**Fig. S32**); therefore, the potency of the proteinogenic compstatin analog appears to be instrumental for the generation of functional peptibodies.

### Cp45 enables design of compstatin-peptibodies with potent complement-inhibition potency and intact PK-enhancement domain

Encouraged by the initial results, we extended our peptibody platform to produce constructs featuring the most affine proteinogenic compstatin analogs, Cp50 and Cp45. Although not comparable to the C3b engagement of pegcetacoplan (*K*_Dapp_ = 15.7 nM), PBL-Cp50 showed improved target affinity when compared to peptibodies containing only the V3I substitution (**Table 2**). Of note, the production efficiency of Cp50-peptibodies in HEK293F cells was substantially lower than with other formats, with the low yield preventing determination of functional complement inhibition by ELISA (**Fig. S12**). In contrast, Cp45-peptibodies could be produced at good yield (~10 mg/L) even without specific platform optimization steps (**Fig. S13** and **S14**). While target binding and *in-vitro* assays serve as an effective measure of the fused-peptide functionality, we sought to directly confirm the homogeneity of the Cp45 peptides when expressed as peptibody. To this end, both PBL- and PBNOL-Cp45 constructs were subjected to limited proteolysis,^48^ by treating the non-denatured peptibodies with trypsin. Subsequently, the peptides were cleaved from the Fc-hinge region and their identities confirmed by analytical LCMS. Although the endocyclic Arg11 of Cp45 is also cleaved in this approach, the presence of the disulfide bond between Cys2-Cys12 allowed us to confirm proper cyclization of Cp45 at the Fc *N*-terminus, with or without the GSGSG linker (**Fig. S33-S37**).

The PBL- and PBNOL-Cp45 constructs both featured potent and comparable inhibitory activity in the CP ELISA (IC_50_ = 1.1 and 1.2 µM, respectively), in a similar range to that measured for pegcetacoplan (**Table 2, Fig. 3A, Fig. S38**). While both constructs also showed strong binding to C3b in SPR, the affinity of the linker-less PBNOL variant was markedly better when compared to Cp45-PBL (**Table 2**). This indicates that the linker region contributes to overall target affinity, rendering it a potential optimization site for future compstatin peptibodies.^43^ Indeed, the affinity of Cp45-PBNOL (*K*_Dapp_ = 26 nM) was in a similar range as pegcetacoplan (*K*_Dapp_ = 18 nM) (**Table 2** and **Fig. S31**), suggesting the peptibody format as a viable alternative to PEGylation for PK enhancement. When compared to the free Cp40 and Cp45 peptides, a ~5-fold loss of inhibitory potency was detected for PBNOL-Cp45 (**Table 2** and **Fig. 3A**). While the PK-modulating effect of the Fc-fusion remains to be confirmed *in vivo*, it is expected that a Cp45-peptibody will align with the broad clinical experience with peptibodies and other Fc fusion constructs.^38, 49, 50^ The potential impact of the human IgG4-Fc segment on plasma residence may therefore likely outweigh the activity loss observed *in vitro*.

**Figure 3.**
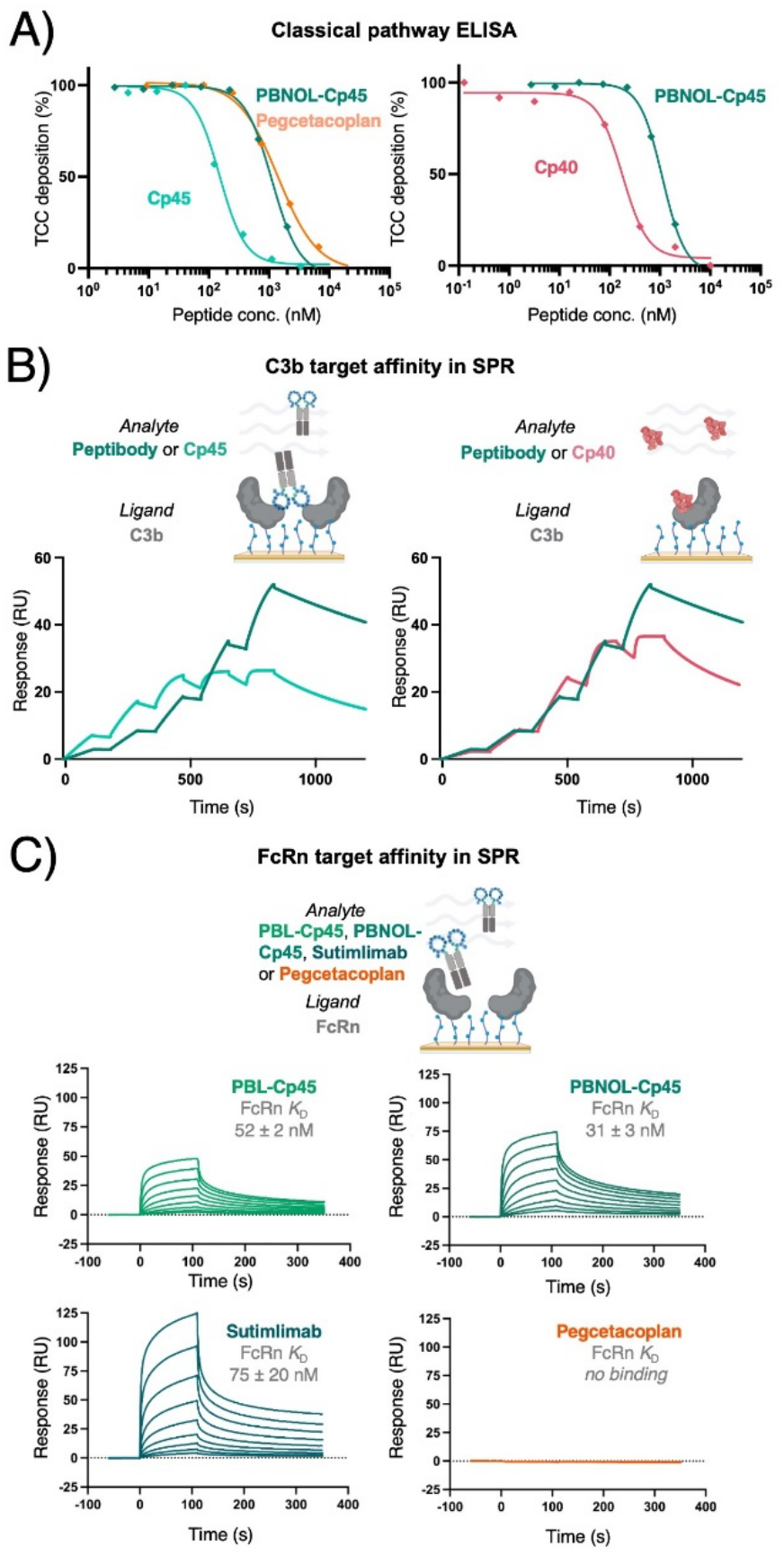
Evaluation of inhibitory potency, target binding and FcRn binding by Cp45-based peptibodies. (A.) *In-vitro* complement inhibition (CP ELISA, 1% NHS) by Cp45, PBNOL-Cp45, pegcetacoplan; and Cp40 (PBL-Cp45 shown in **Fig. S38). (B**) SPR single-cycle kinetic analysis of Cp45, PBNOL-Cp45, and Cp40 binding to immobilized C3b (PBL-Cp45 shown in **Fig. S30). (C**) SPR sensorgrams showing the dose-dependent binding of PBNOL-Cp45, PBL-Cp45, anti-C1s (sutimlimab surrogate), and pegcetacoplan to human FcRn at pH 6.0 (250 nM – 0.977 nM). *K*_D_ values are reported as a mean ± standard deviation of 3 independent runs derived from a steady-state binding model (**ESI S40-46**).

The peptibody format in this work was selected to enable FcRn-mediated recycling as part of the overall PK-enhancement.^32, 38, 49, 50^ While above-mentioned analyses focused on pharmacodynamic (PD) aspects of the fused compstatins, we sought to assess the function of the Fc region by capturing the peptibodies onto protein A/G-coated SPR chips. These proteins specifically bind properly formed Fc regions of IgG antibodies *via* a shared binding epitope with FcRn.^51, 52^ Successful capturing of Cp01-, Cp01-V3I-, and Cp45-containing PNOL-peptibodies on the protein A/G chip was demonstrated by detecting the SPR baseline increase and subsequent binding of soluble C3b (**Fig. S39**); in the latter case, C3b binding correlated with the affinity of the fused peptide, with Cp45-containing peptibodies showing the strongest signal.

To validate PK-relevant FcRn interactions of the Cp45-peptibodies directly, we used SPR to assess their binding to human FcRn. Recombinant biotinylated FcRn was immobilized on streptavidin-coated sensor chips, and PBL-Cp45 and PBNOL-Cp45 were injected in solution. A surrogate of the approved classical pathway inhibitor sutimlimab, a IgG4-based anti-C1s mAb, was included as positive control,^53^ while pegcetacoplan served as negative control. The binding of IgG4-Fc to FcRn is pH dependent, with reported *K*_D_ values of ~100 nM at pH 6, and weak-to-no binding at physiological pH.^54^ Thereby, mAb and peptibodies specifically engage the receptor within the acidic endosome to escape degradation and enable recycling back into circulation.^32^ Indeed, both Cp45 peptibodies and the sutimlimab surrogate showed dose-dependent binding at pH 6 within the expected affinity range (*K*_D_ of 31-75 nM; **Fig. 3C** and **S40-46**). Overall, we could demonstrate the Cp45-peptibodies’ anticipated Fc functionality, which may enable the design of next-generation C3 inhibitors with tunable PK profiles.

While the study presented here primarily focused on engineering the compstatin class for biotechnological applications, our findings also support that IgG4-Fc peptibody formats provide an attractive alternative to PEGylation for PK enhancement, thus offering broad opportunities for future drug development.^55^ Furthermore, the observation that the linker entities connecting compstatin with Fc domain impacts both target affinity and functional potency suggest further room for optimization in construct design. With a C3b binding affinity (*K*_Dapp_) of 25 nM and classical pathway inhibition potency (IC_50_) of 1.2 µM, the most potent compstatin peptibody, PBNOL-Cp45, already provides a promising candidate for preclinical assessment, and a valuable lead compound for developing the peptibody platform towards improved compstatin-class drugs. While the impact of Fc-fusion on the PK/PD properties of compstatin-peptibodies requires further evaluation, the clinical experience with dulaglutide^36^ and other Fc constructs nurtures expectations regarding beneficial stability, manufacturability, and safety profiles while conferring extended and predictable plasma half-life. However, the use of fusion protein–based approaches may also entail limitations, including the need for parenteral administration, potentially higher dosing requirements, and restricted tissue penetration due to increased molecular size. Nevertheless, compstatin-peptibodies may offer a compelling alternative to current approaches, particularly for long-term systemic administration. For example, pegcetacoplan treatment in PNH and C3 glomerulopathy currently requires subcutaneous infusion of ~1 g PEGylated peptide twice weekly.^5^ Even if Fc-receptor engagement has also been proposed to modulate PK profiles of intravitreally administered antibodies,^56, 57^ it remains unclear whether peptibodies could confer advantages for the treatment of ocular disorders. It is important to note that the current study is not empowered to predict or compare clinical features. Rather, it provides *in vitro* validation that IgG4-based peptibody formats can be applied to the compstatin class, thus offering a promising strategy for preclinical development of C3 inhibitors that benefit from both prolonged systemic exposure and environmentally friendly bioproduction.

Overall, this work establishes Cp45 and related proteinogenic compstatin analogs as next-generation molecular scaffolds that bridge the gap between peptide chemistry and biologics. Their compatibility with recombinant expression, coupled with strong functional performance, opens new opportunities for creating modular, fusion-based complement therapeutics, and for integrating compstatin into a broader range of biotechnological and therapeutic applications. In essence, the discovery of fully proteinogenic compstatin analogs transforms the peptide from a synthetic inhibitor into a biological platform, expanding its potential far beyond its original design.

## Methods

### Peptide Synthesis

Peptides were prepared by automated solid-phase peptide synthesis (SPPS), cyclized using H_2_O_2_, and purified by preparative HPLC based on previously established methods and detailed in the supplementary methods.^27^ All peptides were analyzed by HPLC using a reversed-phase C18 column (Waters Atlantis T3, 2.1 x 150 mm, 100 Å, 3 μm) held at 30 °C. A 5-95 % gradient of acetonitrile (+0.1% TFA) in water (+0.1% TFA) was applied over 33 min, and analytes were traced using a UV detector at 214 nm. Peptide identities were confirmed by positive electrospray ionization mass spectrometry (ESI+ MS). Unless otherwise stated, purity of all peptides is >95% as determined by the relative integration of the target peak in the chromatogram recorded at 214 nm. Analytical HPLC data are provided in the supplementary information.

Stock solutions for bioassays were prepared by dissolving the lyophilized peptide in water and measuring the UV absorbance at 280 nm (DS-11 spectrophotometer, DeNovix). Stock concentrations were determined using the calculated molar extinction coefficient at 280 nm for each peptide (PepCalc.com).

### Recombinant expression of peptibodies

Complementary strands of DNA encoding for the sequence of Cp01-V3I and Cp50 were obtained from a commercial supplier (Microsynth AG) and cloned into the pFUSE-hIgG4-Fc2 vector (InvivoGen). For peptibodies based on analogs Cp01, Cp01-I1W, and Cp45, the plasmid of the analog Cp01-V3I was mutated by site-directed mutagenesis. Plasmids were amplified using chemically competent DH5alpha cell, extracted using a Miniprep Kit (Zymo Research, Promega), and gene sequences were confirmed by sanger sequencing (Microsynth AG).

Subsequently, vectors were transfected into HEK293F “FreeStyle” cells (Gibco) using polyethylenimine (PEI). After growing the cells for 1 week, peptibodies secreted to the medium were purified using HiTrap Protein A columns (Cytiva) on an ÄKTA FPLC system (Cytiva). Purity was assessed using SDS-PAGE with a precast 4–20% Mini-PROTEAN® TGX Stain-Free™ Protein Gel (BioRad) under reducing and non-reducing conditions; gel documentation was performed using a ChemiDoc MP imaging system (BioRad). Presence of the Fc-region was confirmed by western blot analysis using an anti-human IgG (Fc) antibody coupled to HRP (Sigma-Aldrich).

Detailed protocols for the production and purification of all peptibodies are provided in the supplementary methods, and oligonucleotide sequences for gene inserts and primers are shown in supplementary tables **S1** and **S2**, respectively.

### Complement inhibition assays (ELISA)

The inhibitory activity of selected peptides in preventing classical pathway-initiated complement activation was evaluated using ELISA-based methods as previously described.^42^ A pegcetacoplan surrogate (MedChemExpress, HY-P3252A) was used as control for the peptibodies. Briefly, flat-bottom MaxiSorp 96-well plates (Thermo Fisher) were coated overnight at room temperature with 33 µg/mL IgM (Sigma) in 0.1 M sodium carbonate buffer (pH 9.8). Plates were washed 5 times with phosphate-buffered saline (PBS pH 7.4) (Dublecco`s, Bioconcept) supplemented with 0.05% Tween-20 (PBS-T). For each inhibitor, serial dilutions were prepared in 1% (v/v) pooled NHS in HBBT++ assay buffer (10 mM HEPES, 150 mM NaCl, pH 7.4, 0.5% BSA, 0.15 mM CaCl_2_, 0.5 mM MgCl_2_, 0.1% Tween-20). Negative controls included each inhibitor in assay buffer alone, assay buffer only, and 1% (v/v) NHS with 10 mM EDTA. HBBT++ with 1% (v/v) pooled NHS served as the 100%-control. After incubating for 1 h at 37 °C and shaking at 700 rpm, the plates were washed 5 times with PBS. Next, 100 µL of biotinylated polyclonal mouse anti-human TCC mAb (1:1000, Hycult Biotech, clone aE11) to detect terminal complement complexes (TCC) was added to each well, followed by 1-h incubation at room temperature while shaking. After another 5 wash steps with PBS-T, 100 µL of HRP-conjugated NeutrAvidin (1:10000, Invitrogen) was added to each well and incubated for 20 min at room temperature while shaking. Plates were washed 5 more times with PBS-T before adding 100 µL of 1-Step™ Turbo TMB-ELISA solution (Thermo Scientific) to each well. The reaction was allowed to develop until a light blue color appeared, then stopped by adding 100 µL of 2 M sulfuric acid. Colorimetric detection was performed at 450 nm using a Synergy HT plate reader (Biotek). All assays were conducted in triplicate and, for the free peptides, normalized against 100% (no inhibitor, 1% (v/v) NHS in buffer) and 0% (1% (v/v) NHS in EDTA buffer) controls. Peptibodies were normalized as 100% and 0% for the highest and lowest absolute values, respectively. Inhibitory curves were fitted using nonlinear regression to a normalized variable slope model in Prism (v9-10, GraphPad).

### Kinetic binding studies

All compstatin analogs were tested for their binding affinity and kinetic profiles by surface plasmon resonance (SPR) using a Biacore T200 instrument (Cytiva, Piscataway, NJ). Experiments were conducted at 25 °C in HBST buffer (10 mM HEPES, 150 mM NaCl, 0.05% Tween-20, pH 7.4). Human C3b (Complement Technology, Tyler, TX, USA) was immobilized via amine-reactive coupling: after activation of carboxymethyldextran hydrogel chips (CMD200M; XanTec, Düsseldorf, Germany) with 1-ethyl-3-(3-dimethylaminopropyl)carbodiimide and *N*-hydroxysuccinimide, C3b (57 nM) in sodium acetate buffer pH 4.5 was injected on 2 flow cells until densities of 1000 and 6000 resonance units (RU) were reached. High-density C3b coatings were used for the analysis of free peptides, whereas low C3b densities were prepared for the assessment of peptibodies and the pegcetacoplan surrogate. The reference flow cell was activated as described above and remaining active sites on all flow cells were blocked with ethanolamine. Flow rates were set at 10 µL/min during immobilization and at 30 µL/min for interaction experiments.

Compstatin analogs were tested in serial two-fold concentration series (0.03 – 2 µM) in a multi-cycle kinetics experiment (ESI-S5), with a surface-regeneration step (1 M NaCl for 30 s) between injections. Individual peptide samples were injected for 120 s, followed by a 180-s dissociation phase. Analog Cp01 was included in each experimental series as reference and internal control. Signals from the reference cell and buffer blank injections were subtracted within each dilution series to correct for buffer effects and injection artefacts. Data were fitted using a 1:1 Langmuir binding model to determine the association (*k*_a_) and dissociation (*k*_d_) rate constants and calculate the equilibration dissociation constant (*K*_D_) based on the equation: *K*_D_ = *k*_d_/*k*_a_.

In the case of Cp40, Cp45, Cp50, all peptibodies, and pegcetacoplan, a single-cycle kinetic titration approach was employed by injecting 5 increasing concentrations of each compound consecutively without regeneration step in-between injections. Individual injections within a cycle were 120 s long with a 5-min dissociation phase between injections. After the highest concentration of each derivative, a dissociation period of 4 h was added to complete dissociation and establish baseline conditions since no suitable regeneration method could be identified. Signals from reference cell and an ensemble of buffer blank injections were subtracted to correct for buffer effects and injection artefacts. Kinetic data was processed with BiaEvaluation (Cytiva) using a single cycle evaluation setup by global fitting each data set to a 1:1 Langmuir binding model for monovalent peptides, and 1:2 bivalent analyte model for the peptibodies and pegcetacoplan.

The reported kinetic parameters for the free peptides indicate mean values and standard deviations of 3 independent experiments. SPR sensorgrams are provided in the supplementary information.

### Capturing of peptibodies on Protein-A/G chips

Peptibodies were immobilized on Protein-A/G sensor chips (XanTec). Experiments were conducted at 25 °C in HBST buffer (10 mM HEPES, 150 mM NaCl, 0.05% Tween-20, pH 7.4). After surface conditioning with 0.5 M glycine (pH 1.5), peptibodies were captured on different flow cells until densities of 900 RU were reached. The flow rate was set at 10 µL/min both for capturing and interaction experiments. To validate target affinity, a serial two-fold dilution series of C3b (500 nM – 3.9 nM) as injected in a multi-cycle kinetics experiment, with a regeneration step (0.1 M Na_2_CO_3_ for 30 s) between injections. Individual protein samples were injected for 300 s, followed by a 600 s dissociation phase. Signals from the reference cell and buffer blank injections were subtracted within each dilution series to correct for buffer effects and injection artefacts. Data were fitted with the 1:2 bivalent analyte model to determine the main association (*k*_a1_) and dissociation (*k*_d1_) rate constants and calculate the apparent equilibrium dissociation constant (*K*_Dapp_) based on the equation: *K*_Dapp_ = *k*_d1_/*k*_a1_.

### Binding of peptibodies to human FcRn

Recombinant biotinylated FcRn (Acro Biosystems; FCM-H82W4) was immobilized on a streptavidin chip (Cytiva, Piscataway, NJ) until a density of ~750 RU was reached. Experiments were conducted at 25 °C in PBS buffer (Dulbecco’s, Bioconcept), with pH adjusted to 6.0 and supplemented with 0.05% Tween-20. The flow rate was set at 10 µL/min for immobilization, and to 30 µL/min for all binding measurements. Peptibodies with and without linker, and surrogates of pegcetacoplan and sutimlimab (MedChemExpress; HY-P99050), were tested in a serial two-fold dilution (250 nM – 1 nM) in a multi-cycle kinetics experiment, with a regeneration phase of 20 seconds with PBS (pH 7.4; Dulbecco’s, Bioconcept) in between injections. Samples were injected for 110 s, followed by a 240 s dissociation phase and a stabilization phase of 1000 s. Signals from the reference cell and buffer blank injections were subtracted within each dilution series to correct for buffer effects and injection artefacts. After each round, the flow cells were washed with 1 M NaCO_3_ which inactivated the recombinant FcRn. Therefore, after each round, the immobilization was repeated as stated above. Since 2 FcRn molecules could bind one peptibody-Fc, thus deviating from a kinetic 1:1 model, *K*_D_ values were derived from a steady-state binding model (**Fig. S40-S42**).

## Data availability

Gene sequences used for the production of peptibodies in this work have been deposited in Genbank under the accession numbers: PBL-Cp01, PZ727200; PBNOL-Cp01, PZ727201; PBL-Cp01-V3I, PZ727202; PBNOL-Cp01-V3I, PZ727203; PBL-Cp50, PZ727204; PBL-Cp01-I1W, PZ727205; PBL-Cp45, PZ727206; PBNOL-Cp45, PZ727207.

## Associated content

The following files available free of charge. Supplementary figures and methods (PDF)

## Author information

### Author contributions

Conceptualization, S.A.V., F.D.M., A.J.L., D.R.; Methodology, S.A.V., F.D.M., A.J.L.; Validation, S.A.V., F.D.M., A.J.L.; Formal analysis, S.A.V., F.D.M., A.J.L.; Investigation, S.A.V., F.D.M., A.J.L.; Resources, J.D.L., D.R.; Data Curation, S.A.V., F.D.M., A.J.L.; Writing – Original Draft, S.A.V, F.D.M., A.J.L, D.R.; Writing – Review & Editing, All; Visualization, S.A.V., F.D.M., A.J.L.; Supervision, S.R., A.J.L., D.R.; Funding acquisition, J.D.L., A.J.L., D.R.

