## Supporting Information for "From Peptide to Peptibody: Fully Proteinogenic Compstatin Analogs Enable Strategies for Fusion Protein Design"

Correspondence

E-mail: d.ricklin@unibas.ch
E-mail: landeraj@unibas.ch

### Table of Contents



**I. Kinetic binding experiments of compstatin peptide analogs against C3b by SPR.** ... 4

**Fig. S1**. Muti-cycle kinetic SPR experiment of **Cp01** against immobilized C3b, with serial two-fold dilutions of concentration (0.03-2 µM). ... 4

**Fig. S2**. Muti-cycle kinetic SPR experiment of **Cp01-V3I** against immobilized C3b, with serial two-fold dilutions of concentration (0.008-0.5 µM). ... 4

**Fig. S3**. Single-cycle kinetic SPR experiment of **Cp50** against immobilized C3b, with serial two-fold dilutions of concentration (6.25-50 nM). ... 4

**Fig. S4**. Muti-cycle kinetic SPR experiment of **Cp01-I1W** against immobilized C3b, with serial two-fold dilutions of concentration (0.008-0.5 µM). ... 5

**Fig. S5**. Single-cycle kinetic SPR experiment of **Cp45** against immobilized C3b, with serial two-fold dilutions of concentration (3.125-50 nM). ... 5

**Fig. S6**. Single-cycle kinetic SPR experiment of **Cp40** against immobilized C3b, with serial two-fold dilutions of concentration (3.125-50 nM). ... 5

**II. FPLC purification of compstatin peptibodies** ... 6

**Fig. S7**. FPLC chromatogram (UV) of **PBNOL-Cp01**, indicating $A_{max}$ and AUC of the target peak. ... 6

**Fig. S8**. FPLC chromatogram (UV) of **PBL-Cp01**, indicating $A_{max}$ and AUC of the target peak. ... 6

**Fig. S9**. FPLC chromatogram (UV) of **PBNOL-Cp01-V3I**, indicating $A_{max}$ and AUC of the target peak. ... 6

**Fig. S10**. FPLC chromatogram (UV) of **PBL-Cp01-V3I**, indicating $A_{max}$ and AUC of the target peak. ... 7

**Fig. S11**. FPLC chromatogram (UV) of **PBL-Cp01-I1W**, indicating $A_{max}$ and AUC of the target peak. ... 7

**Fig. S12**. FPLC chromatogram (UV) of **PBL-Cp50**, indicating $A_{max}$ and AUC of the target peak. ... 7

**Fig. S13**. FPLC chromatogram (UV) of **PBNOL-Cp45**, indicating $A_{max}$ and AUC of the target peak. ... 8

**Fig. S14**. FPLC chromatogram (UV) of **PBL-Cp45**, indicating $A_{max}$ and AUC of the target peak. ... 8

**III. SDS-PAGE analysis of compstatin peptibodies** ... 9

**Fig. S15**. SDS-PAGE analysis of **PBNOL-Cp01**. ... 9

**Fig. S16**. SDS-PAGE analysis of **PBL-Cp01**. ... 9

**Fig. S17**. SDS-PAGE analysis of **PBNOL-Cp01-V3I**. ... 10

**Fig. S18**. SDS-PAGE analysis of **PBL-Cp01-V3I**. ... 10

**Fig. S19**. SDS-PAGE analysis of **PBL-Cp01-I1W**. ... 11

**IV. Kinetic binding experiments of peptibody analogs and pegcetacoplan against C3b by SPR.** ... 13

**Fig. S23**. Single-cycle kinetic SPR experiment of **PBL-Cp01** against immobilized C3b, with serial two-fold dilutions of concentration (62.5-1000 nM). ... 13

**Fig. S24**. Single-cycle kinetic SPR experiment of **PBNOL-Cp01** against immobilized C3b, with serial two-fold dilutions of concentration (62.5-1000 nM). ... 13

**Fig. S25**. Single-cycle kinetic SPR experiment of **PBL-Cp01-V3I** against immobilized C3b, with serial two-fold dilutions of concentration (31.25-500 nM). ... 14

**Fig. S26**. Single-cycle kinetic SPR experiment of **PBNOL-Cp01-V3I** against immobilized C3b, with serial two-fold dilutions of concentration (31.25-500 nM). ... 14

**Fig. S27**. Single-cycle kinetic SPR experiment of **PBNOL-Cp01-I1W** against immobilized C3b, with serial two-fold dilutions of concentration (62.5-1000 nM). ... 14

**Fig. S28**. Single-cycle kinetic SPR experiment of **PBL-Cp50** against immobilized C3b, with serial two-fold dilutions of concentration (31.25-500 nM). ... 15

**Fig. S29**. Single-cycle kinetic SPR experiment of **PBL-Cp45** against immobilized C3b, with serial two-fold dilutions of concentration (15.625-250 nM). ... 15

**Fig. S30**. Single-cycle kinetic SPR experiment of **PBNOL-Cp45** against immobilized C3b, with serial two-fold dilutions of concentration (15.625-250 nM). ... 15

**Fig. S31**. Single-cycle kinetic SPR experiment of **pegcetacoplan** against immobilized C3b, with serial two-fold dilutions of concentration (6.25-100 nM). ... 16

**V. In-vitro complement inhibition by PBL-Cp01-I1W** ... 17

**Fig. S32**. Inhibition curve of PBL-Cp01-I1W in classical pathway complement activation ELISA with 1% normal human serum. ... 17

**VI. Confirmation of fused-Cp45 in peptibodies by limited proteolysis and LCMS analysis** ... 18

- **Fig. S33**. Schematic workflow for limited proteolysis of **PBL-Cp45** ... 18
- **Fig. S34**. Schematic workflow for limited proteolysis of PBNOL-Cp45. ... 19
- **Fig. S35**. Total ion chromatograms (TIC) of reduced and non-reduced **PBL-Cp45** digests. ... 19
- **Fig. S36**. Total ion chromatograms (TIC) of reduced and non-reduced **PBNOL-Cp45** digests. ... 20
- **Fig. S37**. Extracted ion chromatogram (EIC) to confirm proper disulfide formation in **PBNOL-Cp45**. ... 20

**VII. In-vitro complement inhibition by PBL-Cp45** ... 21

- **Fig. S38**. Inhibition curve of PBL-Cp45 in classical pathway complement activation ELISA with 1% normal human serum. ... 21

**VIII. Binding experiments of peptibodies to solution C3b following capture on protein A/G coated chips** ... 22

- **Fig. S39**. Binding of PBNOL-Cp01, -Cp01-V3I and -Cp45 to solution C3b (7.75-500 nM), following their capture onto a protein A/G coated sensor chip. ... 22

**IV. Binding experiments of Cp45 peptibodies and controls against FcRn by SPR** ... 23

- **Fig. S40**. Three independent repeats of multi-cycle kinetic SPR experiments of **PBL-Cp45** against immobilized FcRn, with serial two-fold dilutions of concentration (0.98-250 nM). ... 23
- **Fig. S41**. Three independent repeats of multi-cycle kinetic SPR experiments of **PBNOL-Cp45** against immobilized FcRn, with serial two-fold dilutions of concentration (0.98-250 nM). ... 23
- **Fig. S42**. Three independent repeats of multi-cycle kinetic SPR experiments of **sutimlimab** against immobilized FcRn, with serial two-fold dilutions of concentration (0.98-250 nM). ... 23
- **Fig. S43**. Three independent repeats of multi-cycle kinetic SPR experiments of **pegcetacoplan** against immobilized FcRn, with serial two-fold dilutions of concentration (0.98-250 nM). ... 23
- ... 24
- **Fig. S44**. Steady-state data curves for binding experiments of **PBL-Cp45** against immobilized FcRn. ... 24
- ... 24
- **Fig. S45**. Steady-state data curves for binding experiments of **PBNOL-Cp45** against immobilized FcRn. ... 24
- **Fig. S46**. Steady-state data curves for binding experiments of **sutimlimab** against immobilized FcRn. ... 24

**V. Supplementary materials and methods** ... 25

- **Table S1**. complementary DNA-strands for cloning into the pFUSE-hIgG4-Fc2 vector. ... 27
- **Table S2**. Primers used for site-directed mutagenesis ... 27

**VI. Peptide structures and analytical data** ... 28

### I. Kinetic binding experiments of compstatin peptide analogs against C3b by SPR.

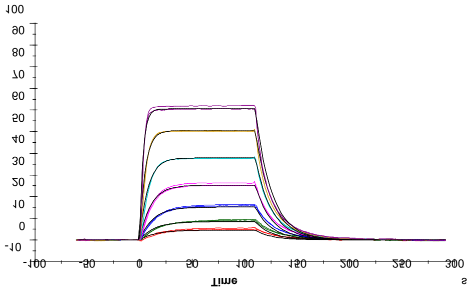


**Fig. S1**. Muti-cycle kinetic SPR experiment of **Cp01** against immobilized C3b, with serial two-fold dilutions of concentration (0.03-2 µM).

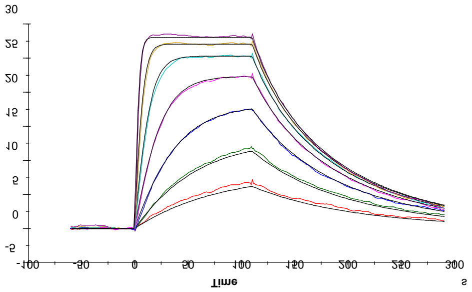


**Fig. S2**. Muti-cycle kinetic SPR experiment of **Cp01-V3I** against immobilized C3b, with serial two-fold dilutions of concentration (0.008-0.5 µM).

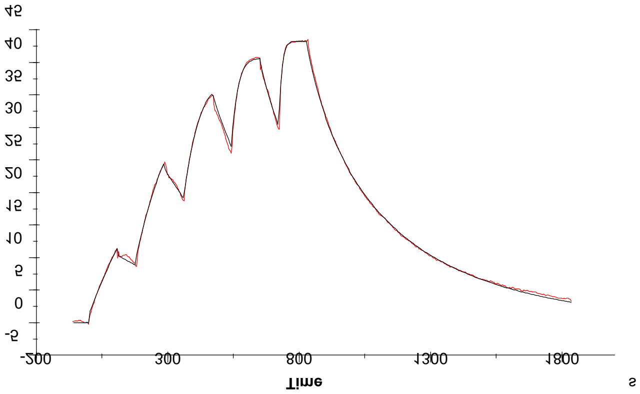


**Fig. S3**. Single-cycle kinetic SPR experiment of **Cp50** against immobilized C3b, with serial two-fold dilutions of concentration (6.25-50 nM).

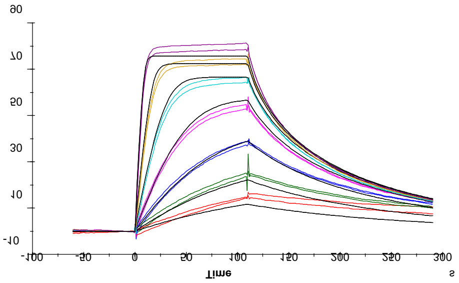


**Fig. S4**. Muti-cycle kinetic SPR experiment of **Cp01-I1W** against immobilized C3b, with serial two-fold dilutions of concentration (0.008-0.5 µM).

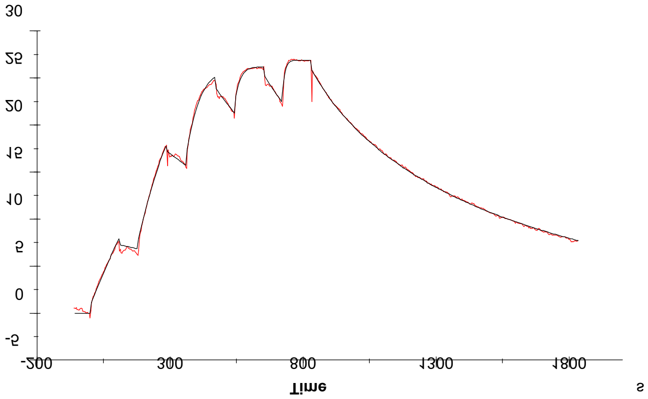


**Fig. S5**. Single-cycle kinetic SPR experiment of **Cp45** against immobilized C3b, with serial two-fold dilutions of concentration (3.125-50 nM).

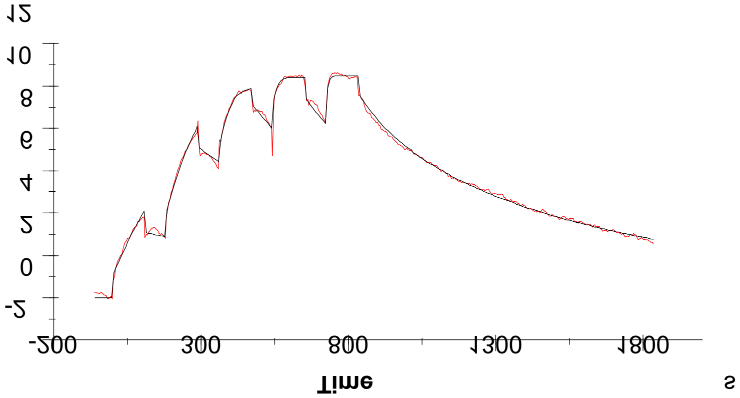


**Fig. S6**. Single-cycle kinetic SPR experiment of **Cp40** against immobilized C3b, with serial two-fold dilutions of concentration (3.125-50 nM).

### II. FPLC purification of compstatin peptibodies

Peptibodies were purified using a 1mL HiTrap Protein A column (Cytiva) on an ÄKTA FPLC system (GE Healthcare). Maximal height of the target peaks (in mAU) and integrated peak area (AUC, in mL*mAU) are shown to compare the different yields of the peptibodies.

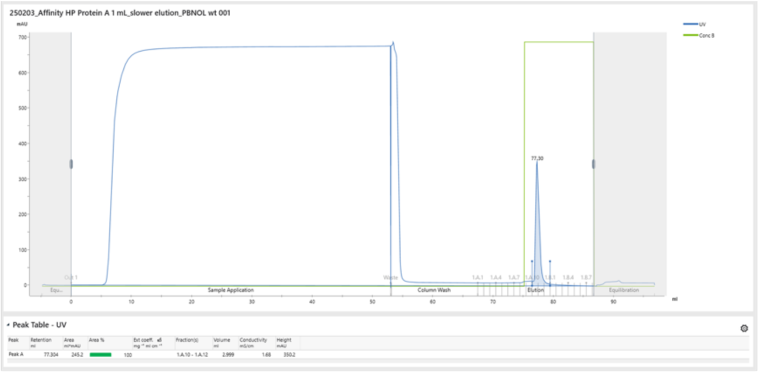



Peak Table - UV

| Peak | Retention ml | Area ml*mAU | Area % | Ext coeff. $mg^{-1}$ ml $cm^{-1}$ | Fraction(s) | Volume ml | Conductivity mS/cm | Height mAU |
| --- | --- | --- | --- | --- | --- | --- | --- | --- |
| Peak A | 77.304 | 245.2 | 100 | | 1.A.10 - 1.A.12 | 2.999 | 1.68 | 350.2 |

Maximal Height of the Peak: 350.2 mAU, AUC of the Peak: 245.2 mL*mAU

**Fig. S7**. FPLC chromatogram (UV) of **PBNOL-Cp01**, indicating $A_{max}$ and AUC of the target peak.

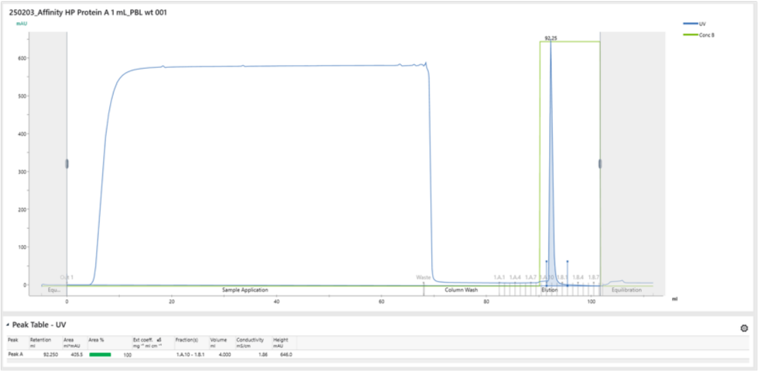



Peak Table - UV

| Peak | Retention ml | Area ml*mAU | Area % | Ext coeff. $mg^{-1}$ ml $cm^{-1}$ | Fraction(s) | Volume ml | Conductivity mS/cm | Height mAU |
| --- | --- | --- | --- | --- | --- | --- | --- | --- |
| Peak A | 92.250 | 405.5 | 100 | | 1.A.10 - 1.B.1 | 4.000 | 1.86 | 646.0 |

Maximal Height of the Peak: 646.0 mAU, AUC of the Peak: 405.5 mL*mAU

**Fig. S8**. FPLC chromatogram (UV) of **PBL-Cp01**, indicating $A_{max}$ and AUC of the target peak.

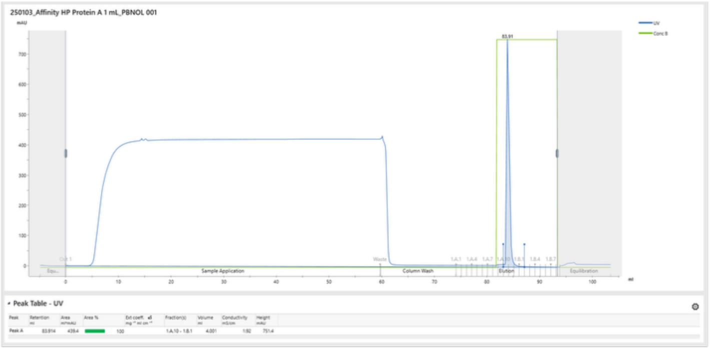



Peak Table - UV

| Peak | Retention ml | Area ml*mAU | Area % | Ext coeff. $mg^{-1}$ ml $cm^{-1}$ | Fraction(s) | Volume ml | Conductivity mS/cm | Height mAU |
| --- | --- | --- | --- | --- | --- | --- | --- | --- |
| Peak A | 83.914 | 439.4 | 100 | | 1.A.10 - 1.B.1 | 4.001 | 1.92 | 751.4 |

Maximal Height of the Peak: 751.4 mAU, AUC of the Peak: 439.4 mL*mAU

**Fig. S9**. FPLC chromatogram (UV) of **PBNOL-Cp01-V3I**, indicating $A_{max}$ and AUC of the target peak.

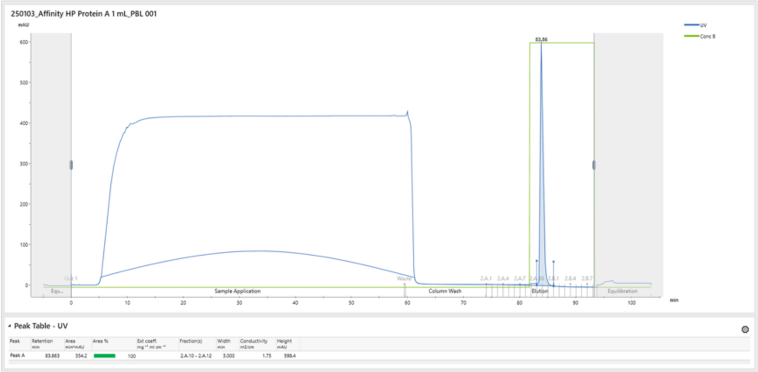


Peak Table - UV

| Peak | Retention<br>min | Area<br>min*mAU | Area % | Ext coeff.<br>$mg^{-1}$ ml $cm^{-1}$ | Fraction(s) | Width<br>min | Conductivity<br>mS/cm | Height<br>mAU |
| --- | --- | --- | --- | --- | --- | --- | --- | --- |
| Peak A | 83.863 | 354.2 | 100 | | 2.A.10 - 2.A.12 | 3.000 | 1.75 | 598.4 |

Maximal Height of the Peak: 598.4 mAU, AUC of the Peak: 354.2 mL*mAU

**Fig. S10**. FPLC chromatogram (UV) of **PBL-Cp01-V3I**, indicating $A_{max}$ and AUC of the target peak.

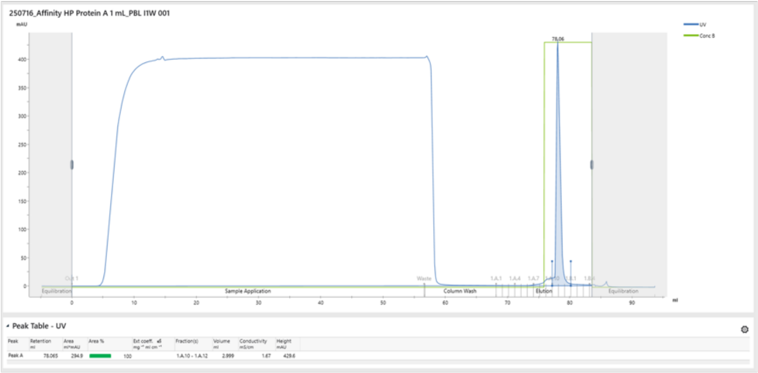


Peak Table - UV

| Peak | Retention<br>ml | Area<br>ml*mAU | Area % | Ext coeff.<br>$mg^{-1}$ ml $cm^{-1}$ | Fraction(s) | Volume<br>ml | Conductivity<br>mS/cm | Height<br>mAU |
| --- | --- | --- | --- | --- | --- | --- | --- | --- |
| Peak A | 78.065 | 294.9 | 100 | | 1.A.10 - 1.A.12 | 2.999 | 1.67 | 429.6 |

Maximal Height of the Peak: 429.6 mAU, AUC of the Peak: 294.9 mL*mAU

**Fig. S11**. FPLC chromatogram (UV) of **PBL-Cp01-I1W**, indicating $A_{max}$ and AUC of the target peak.

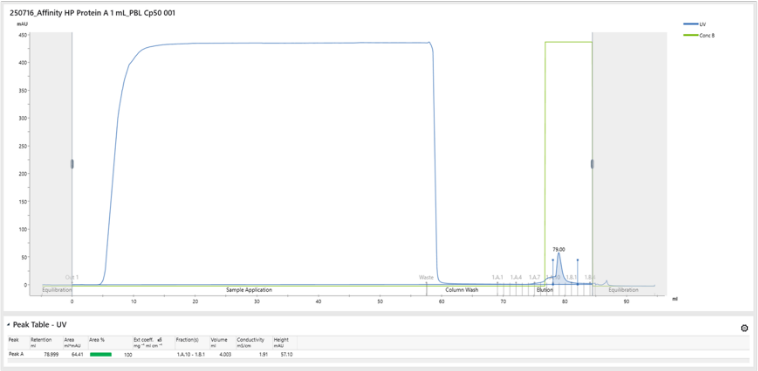


Peak Table - UV

| Peak | Retention<br>ml | Area<br>ml*mAU | Area % | Ext coeff.<br>$mg^{-1}$ ml $cm^{-1}$ | Fraction(s) | Volume<br>ml | Conductivity<br>mS/cm | Height<br>mAU |
| --- | --- | --- | --- | --- | --- | --- | --- | --- |
| Peak A | 78.999 | 64.41 | 100 | | 1.A.10 - 1.B.1 | 4.003 | 1.91 | 57.10 |

Maximal Height of the Peak: 57.10 mAU, AUC of the Peak: 64.41 mL*mAU

**Fig. S12**. FPLC chromatogram (UV) of **PBL-Cp50**, indicating $A_{max}$ and AUC of the target peak.

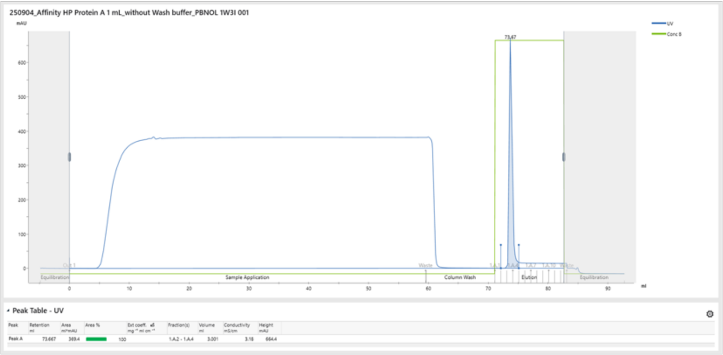


Peak Table - UV

| Peak | Retention<br>ml | Area<br>ml*mAU | Area % | Ext coeff.<br>$mg^{-1}$ ml $cm^{-1}$ | Fraction(s) | Volume<br>ml | Conductivity<br>mS/cm | Height<br>mAU |
| --- | --- | --- | --- | --- | --- | --- | --- | --- |
| Peak A | 73.667 | 369.4 | 100 | | 1.A.2 - 1.A.4 | 3.001 | 3.18 | 664.4 |

Maximal Height of the Peak: 664.4 mAU, AUC of the Peak: 369.4 mL*mAU

**Fig. S13**. FPLC chromatogram (UV) of **PBNOL-Cp45**, indicating $A_{max}$ and AUC of the target peak.

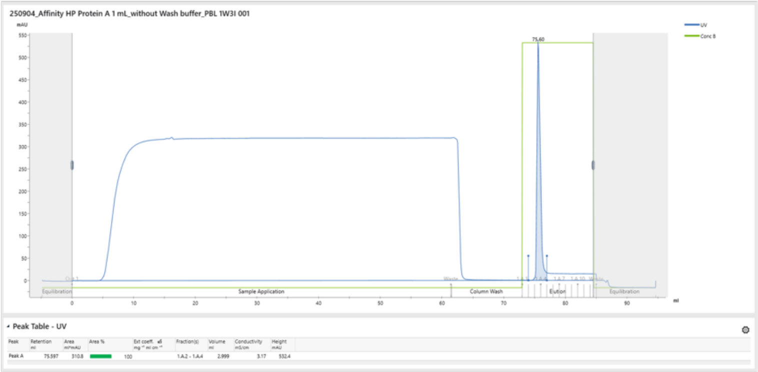


Peak Table - UV

| Peak | Retention<br>ml | Area<br>ml*mAU | Area % | Ext coeff.<br>$mg^{-1}$ ml $cm^{-1}$ | Fraction(s) | Volume<br>ml | Conductivity<br>mS/cm | Height<br>mAU |
| --- | --- | --- | --- | --- | --- | --- | --- | --- |
| Peak A | 75.597 | 310.8 | 100 | | 1.A.2 - 1.A.4 | 2.999 | 3.17 | 532.4 |

Maximal Height of the Peak: 532.4 mAU, AUC of the Peak: 310.8 mL*mAU

**Fig. S14**. FPLC chromatogram (UV) of **PBL-Cp45**, indicating $A_{max}$ and AUC of the target peak.

### III. SDS-PAGE analysis of compstatin peptibodies

During purification, samples were taken away for SDS-PAGE analysis. Samples of the supernatant before the FPLC, samples of the FPLC-flow-through, samples during the FPLC wash-phase, samples of the concentrator tubes flow-through and end samples were measured. Mini-PROTEAN TGX Stain-Free Precast Gels from BioRad were used for the SDS-PAGE.

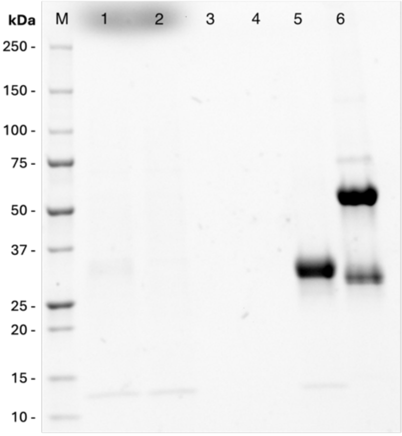


**M**: Protein Marker, **1**: sample before FPLC, **2**: FPLC-flow-through, **3:** sample during the FPLC wash phase, **4**: flow-through of concentrator/buffer exchange, **5**: end product with reducing buffer, **6**: end product with non-reducing buffer

**Fig. S15**. SDS-PAGE analysis of **PBNOL-Cp01**.

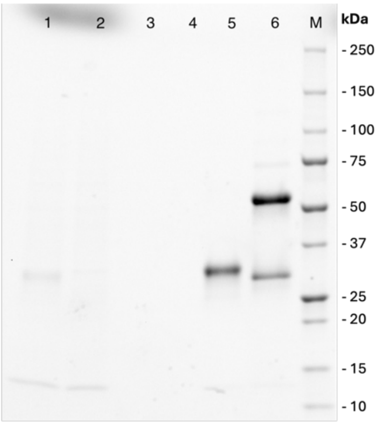


**M**: Protein Marker, **1**: sample before FPLC, **2**: FPLC-flow-through, **3:** sample during the FPLC wash phase, **4**: flow-through of concentrator/buffer exchange, **5**: end product with reducing buffer, **6**: end product with non-reducing buffer

**Fig. S16**. SDS-PAGE analysis of **PBL-Cp01**.

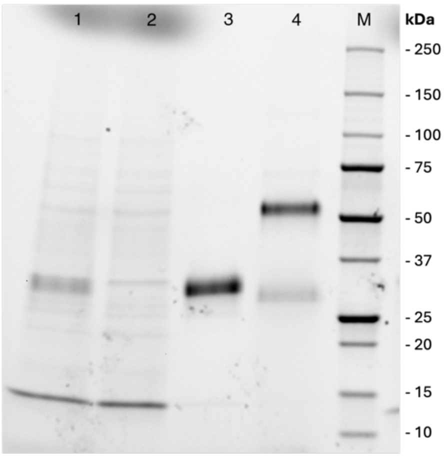


**M**: Protein Marker, **1**: sample before FPLC, **2**: FPLC-flow-through, **3**: end product with reducing buffer, **4**: end product with non-reducing buffer

**Fig. S17**. SDS-PAGE analysis of **PBNOL-Cp01-V3I**.

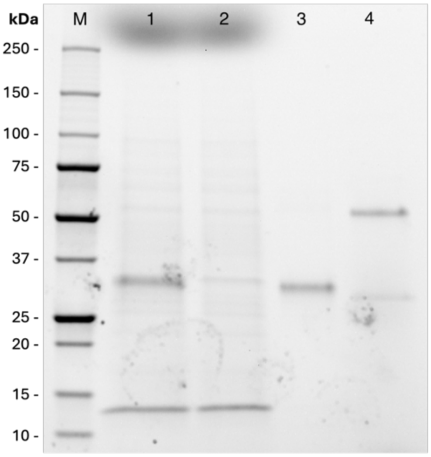


**M**: Protein Marker, **1**: sample before FPLC, **2**: FPLC-flow-through, **3**: end product with reducing buffer, **4**: end product with non-reducing buffer

**Fig. S18**. SDS-PAGE analysis of **PBL-Cp01-V3I**.

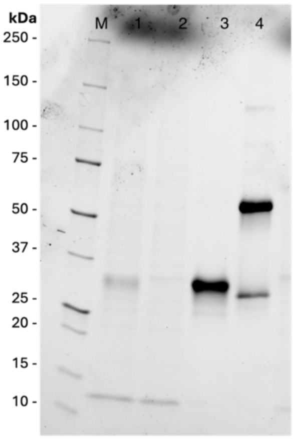


**M:** Protein Marker, **1:** sample before FPLC, **2:** FPLC-flow-through, **3:** end product with reducing buffer, **4:** end product with non-reducing buffer

**Fig. S19**. SDS-PAGE analysis of **PBL-Cp01-I1W**.

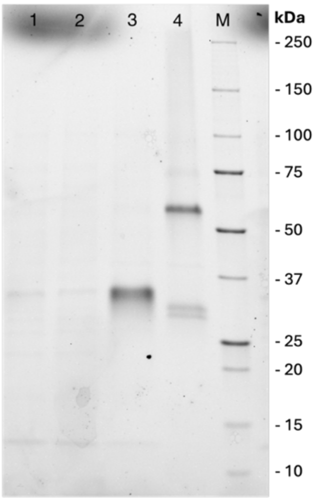


**M:** Protein Marker, **1:** sample before FPLC, **2:** FPLC-flow-through, **3:** end product with reducing buffer, **4:** end product with non-reducing buffer

**Fig. S20**. SDS-PAGE analysis of **PBL-Cp50.**

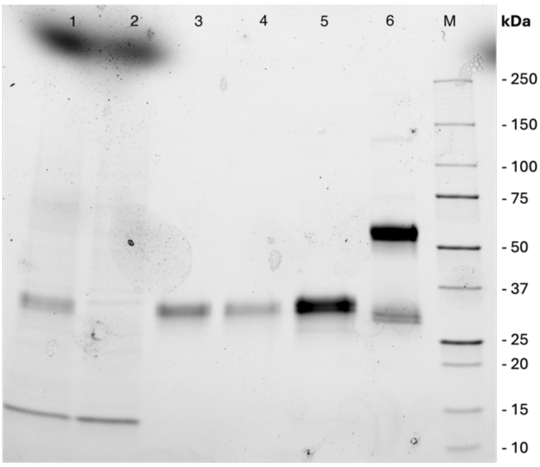


**M**: Protein Marker, **1**: sample before FPLC, **2**: FPLC-flow-through, **3+4**: flow-through of concentrator/buffer exchange, **5**: end product with reducing buffer, **6**: end product with non-reducing buffer

**Fig. S21**. SDS-PAGE analysis of **PBNOL-Cp45.**

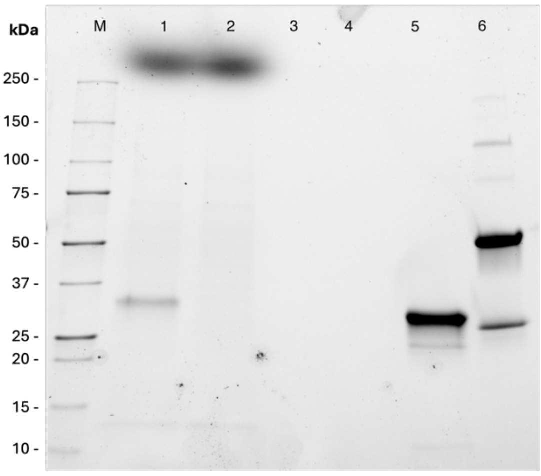


**M**: Protein Marker, **1**: sample before FPLC, **2**: FPLC-flow-through, **3+4**: flow-through of concentrator/buffer exchange, **5**: end product with reducing buffer, **6**: end product with non-reducing buffer

**Fig. S22**. SDS-PAGE analysis of **PBL-Cp45.**

### IV. Kinetic binding experiments of peptibody analogs and pegcetacoplan against C3b by SPR.

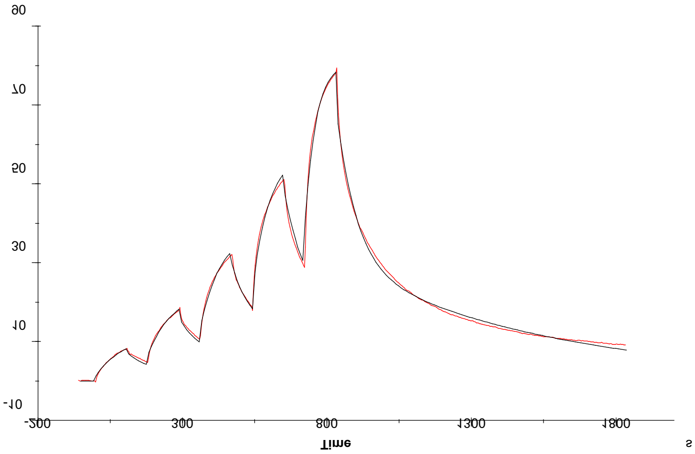


**Fig. S23**. Single-cycle kinetic SPR experiment of **PBL-Cp01** against immobilized C3b, with serial two-fold dilutions of concentration (62.5-1000 nM).

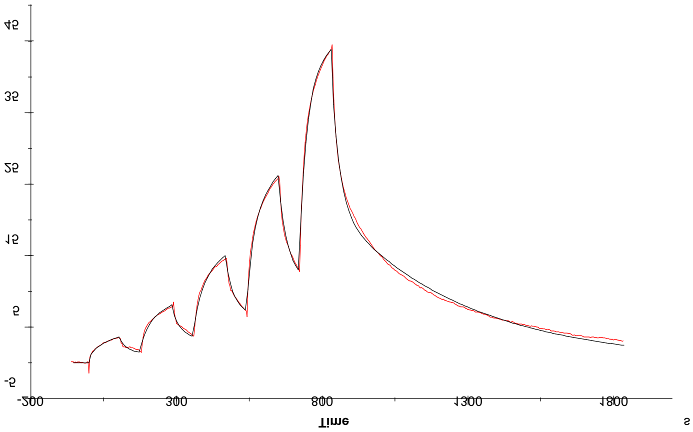


**Fig. S24**. Single-cycle kinetic SPR experiment of **PBNOL-Cp01** against immobilized C3b, with serial two-fold dilutions of concentration (62.5-1000 nM).

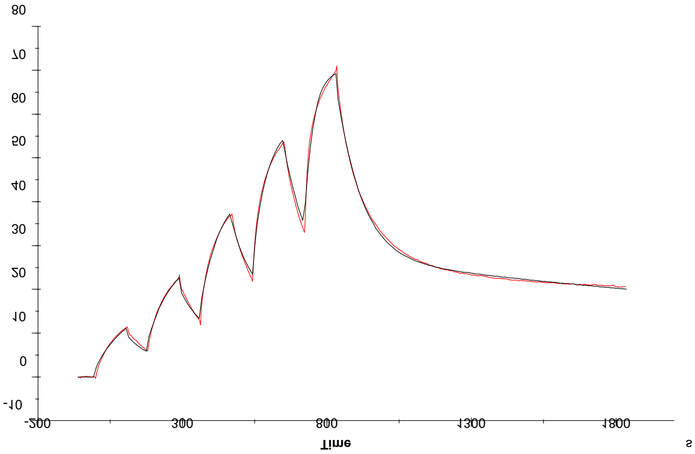


**Fig. S25**. Single-cycle kinetic SPR experiment of **PBL-Cp01-V3I** against immobilized C3b, with serial two-fold dilutions of concentration (31.25-500 nM).

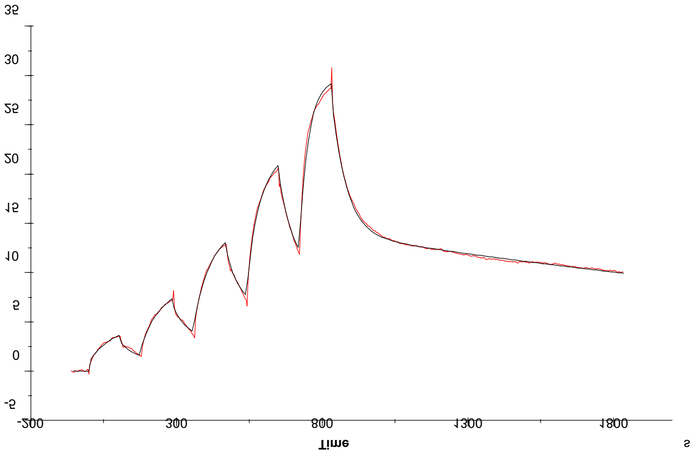


**Fig. S26**. Single-cycle kinetic SPR experiment of **PBNOL-Cp01-V3I** against immobilized C3b, with serial two-fold dilutions of concentration (31.25-500 nM).

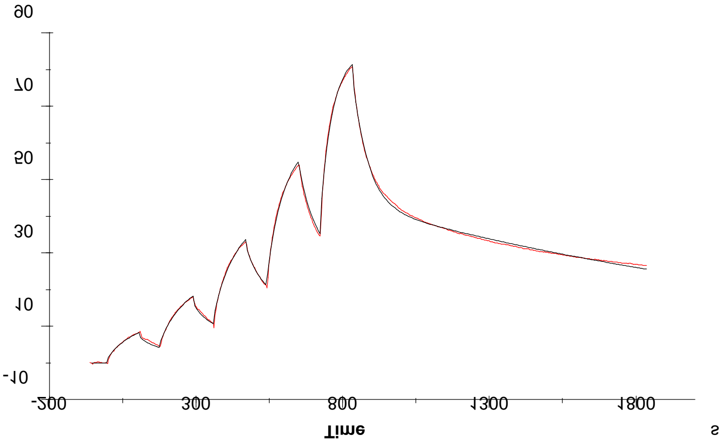


**Fig. S27**. Single-cycle kinetic SPR experiment of **PBNOL-Cp01-I1W** against immobilized C3b, with serial two-fold dilutions of concentration (62.5-1000 nM).

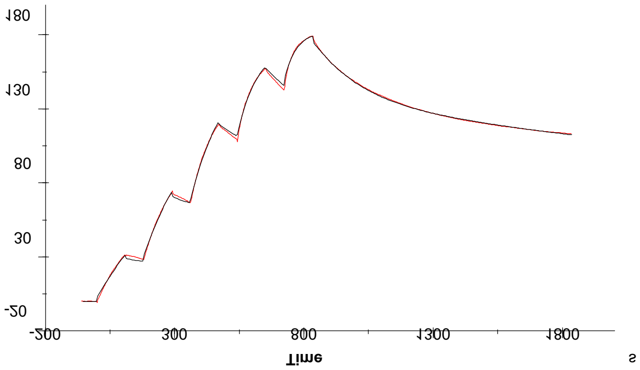


**Fig. S28**. Single-cycle kinetic SPR experiment of **PBL-Cp50** against immobilized C3b, with serial two-fold dilutions of concentration (31.25-500 nM).

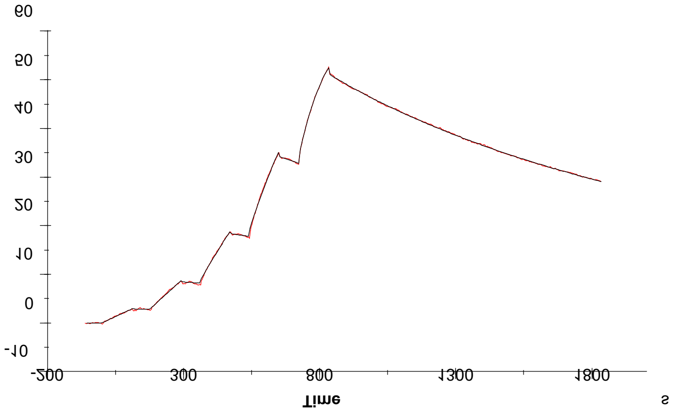


**Fig. S29**. Single-cycle kinetic SPR experiment of **PBL-Cp45** against immobilized C3b, with serial two-fold dilutions of concentration (15.625-250 nM).

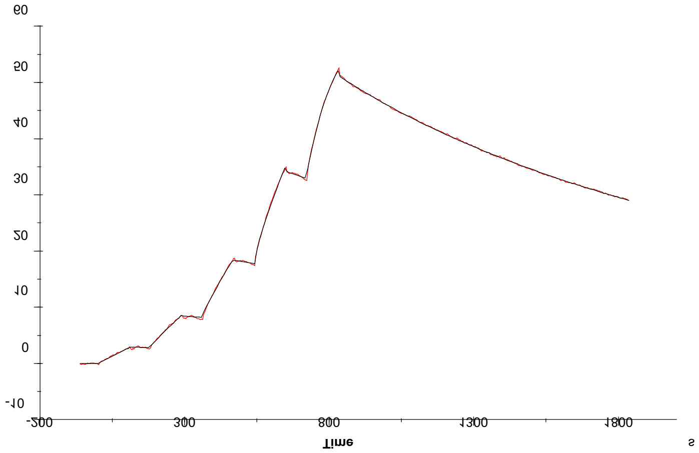


**Fig. S30**. Single-cycle kinetic SPR experiment of **PBNOL-Cp45** against immobilized C3b, with serial two-fold dilutions of concentration (15.625-250 nM).

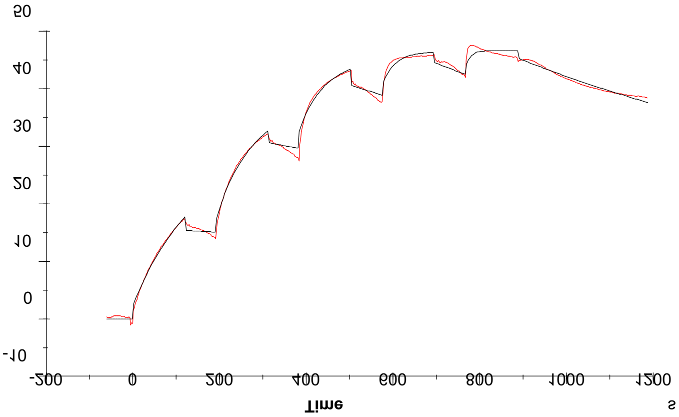


**Fig. S31**. Single-cycle kinetic SPR experiment of **pegcetacoplan** against immobilized C3b, with serial two-fold dilutions of concentration (6.25-100 nM).

### V. In-vitro complement inhibition by PBL-Cp01-I1W

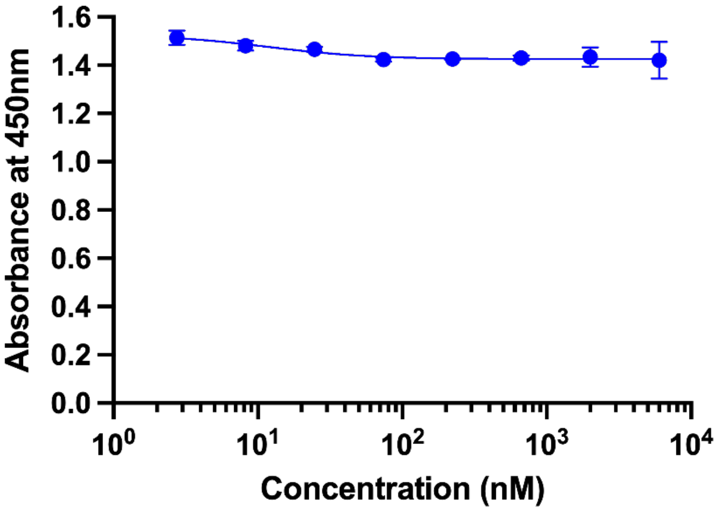


**Fig. S32**. Inhibition curve of PBL-Cp01-I1W in classical pathway complement activation ELISA with 1% normal human serum.

### VI. Confirmation of fused-Cp45 in peptibodies by limited proteolysis and LCMS analysis

To confirm the correct identity of the Cp45 (±linker) encoded at the *N*-terminus of the IgG4-Fc, a limited proteolytic digestion analysis was performed (**Fig. S33-S34**). PBL-Cp45 or PBNOL-Cp45 (0.1 mg/mL) were incubated at a 1:20 (enzyme:protein) ratio with trypsin (sequencing grade; Promega), in tris buffer (50 mM, pH 8) in a final volume of 100 µL. The digestion reactions were incubated for 1 hr at 37 °C with shaking at 600 rpm. For non-reduced samples, a 50 µL aliquot of the reaction was quenched by adding aqueous formic acid (0.3%, 250 µL). For reduced samples, a 50 µL aliquot of the reaction was quenched by adding aqueous formic acid (0.3%, 250 µL) containing TCEP-HCl (5 mM). The analysis of both reduced and non-reduced samples provides additional confidence in assignment of correct disulfide bond-pairings in the Cp45 fragments. The quenched reactions were allowed to stand at room-temperature for 30 mins, and were then cleaned up using peptide desalting spin columns (Pierce, ThermoFisher) according to manufacturer instructions. Briefly, after packing and equilibration (0.1% formic acid in water) of the spin columns, 300 µL of each sample was loaded. The column was centrifuged at 3 kRCF for 1 minute, and the flow-through discarded. The sample-loaded columns were then washed three-times with 300 µL of 0.1% formic acid in water (3 kRCF, 1 min), and the samples eluted by washing twice with 300 µL of 0.1% formic acid in 50/50 water/acetonitrile (3 kRCF, 1 min). The collected samples were then flash frozen in liquid nitrogen and lyophilized.

For sample analysis, the lyophilized peptide digests were redissolved in 20 µL of 0.1% formic acid/10% acetonitrile in water and loaded into HPLC autosampler vials. The sample analysis was performed by LCMS using an Agilent 1260 Infinity II instrument coupled to an online QQQ mass spectrometer (Agilent 6410). Chromatographic separation was achieved using a RP-C18 column (Waters Symmetry300, 4.6 x 250 mm, 5 µm, 300 Å) at a flow rate of 1 mL/min held at 40 °C. The mobile phases consisted of solvent A (water + 0.1% formic acid) and solvent B (acetonitrile + 0.1% formic acid). The samples (10 µL) were injected and eluted with a gradient of 5-70% B in A over 50 minutes. Peptides were detected by positive electrospray ionization (ESI+ MS) using a mass window of 200-2000 m/z. The recorded total ion chromatograms (TIC) were used for the identification of fragments corresponding to Cp45 (**Fig. S25-S36**). In the case where definitive assignment could not be made from integrated mass spectra alone (PBNOL-Cp45), an additional extracted ion chromatogram (EIC) was generated at the anticipated peptide m/z values (±0.2 m/z).

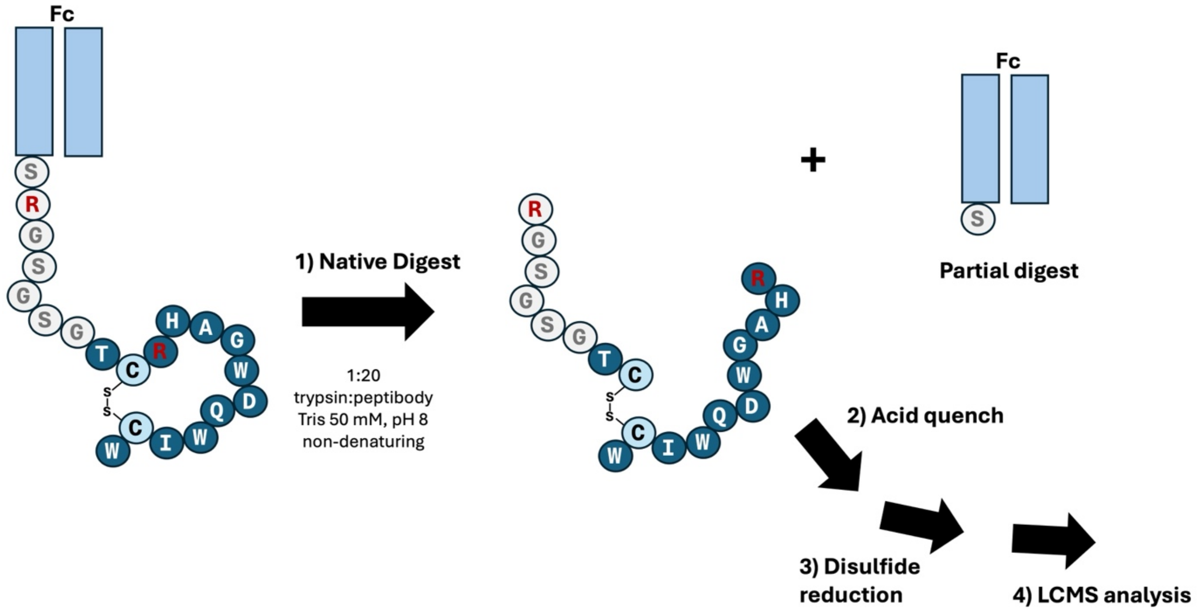


**Fig. S33**. Schematic workflow for limited proteolysis of **PBL-Cp45**

The expected structure of the released, cleaved peptide fragment corresponding to fused Cp45 with linker polypeptide.

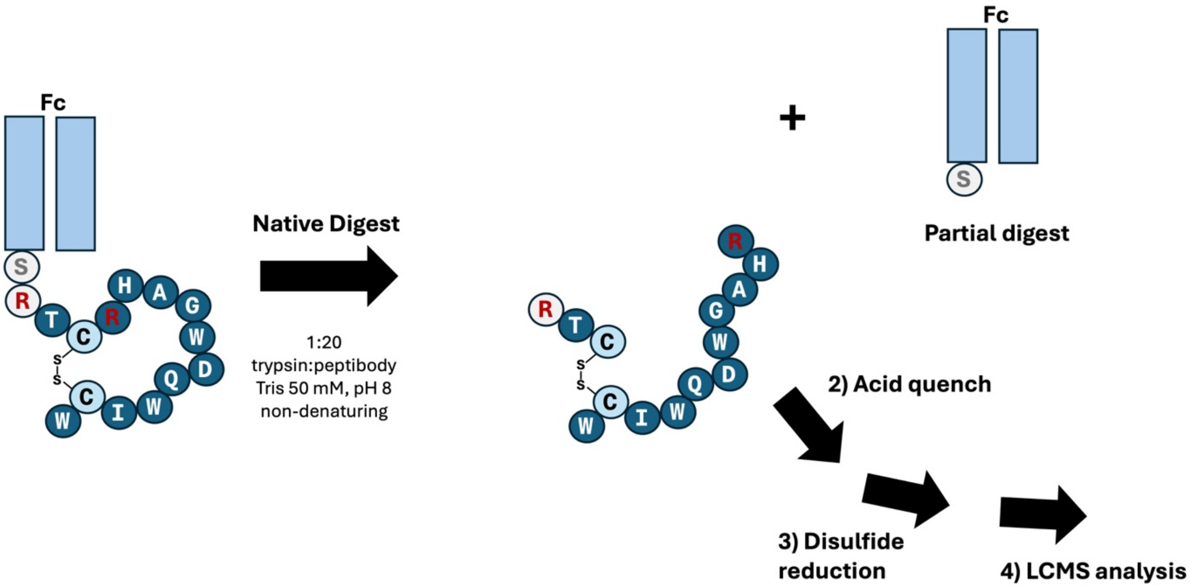


**Fig. S34**. Schematic workflow for limited proteolysis of PBNOL-Cp45.

The expected structure of the released, cleaved peptide fragment corresponding to fused Cp45 without linker.

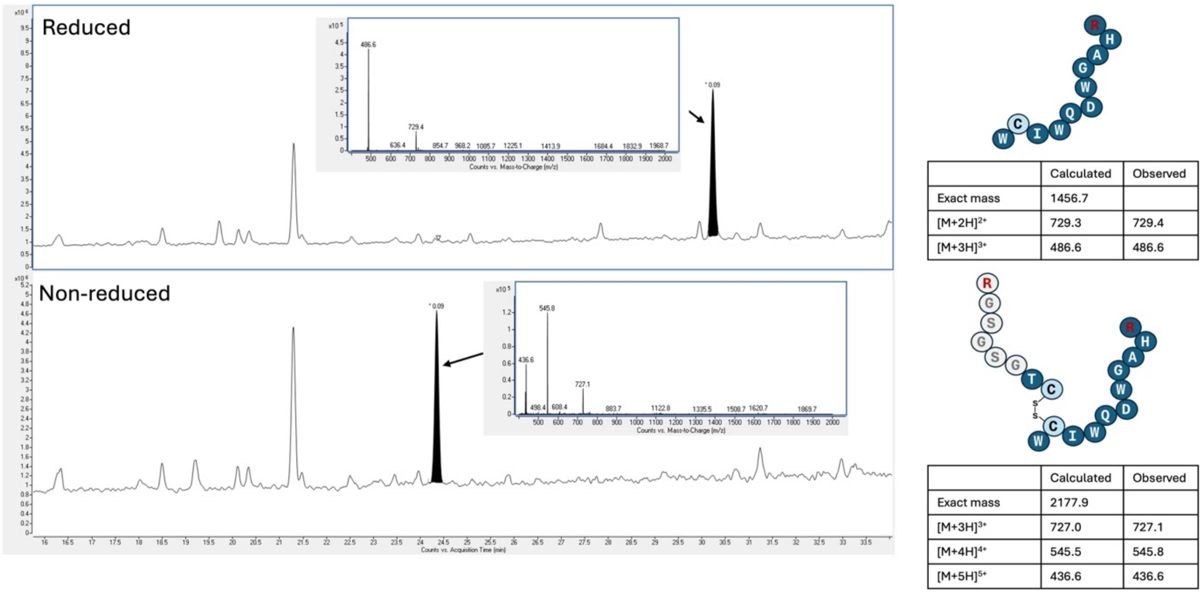


| | Calculated | Observed |
|---|---|---|
| Exact mass | 1456.7 | |
| $[M+2H]^{2+}$ | 729.3 | 729.4 |
| $[M+3H]^{3+}$ | 486.6 | 486.6 |

| | Calculated | Observed |
|---|---|---|
| Exact mass | 2177.9 | |
| $[M+3H]^{3+}$ | 727.0 | 727.1 |
| $[M+4H]^{4+}$ | 545.5 | 545.8 |
| $[M+5H]^{5+}$ | 436.6 | 436.6 |

**Fig. S35**. Total ion chromatograms (TIC) of reduced and non-reduced **PBL-Cp45** digests.

Peaks corresponding to Cp45 are colored in black, with the integrated mass spectrum shown in the insets. The observed masses correspond to the expected cleavage fragments under both reduced, and non-reduced conditions. The peak observed under reducing conditions is not visible in the non-reduced sample, thus confirming that Cp45 correctly cyclized when fused to the IgG4-Fc.

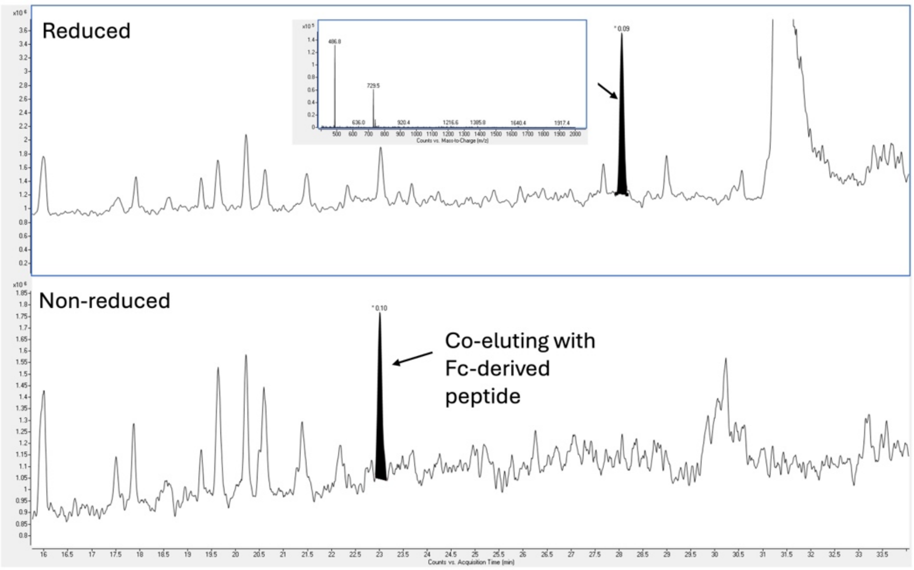


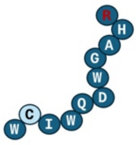


| | Calculated | Observed |
| --- | --- | --- |
| Exact mass | 1456.7 | |
| $[M+2H]^{2+}$ | 729.3 | 729.5 |
| $[M+3H]^{3+}$ | 486.6 | 486.8 |

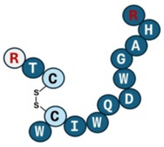


| | Calculated | Observed |
| --- | --- | --- |
| Exact mass | 1832.8 | |
| $[M+3H]^{3+}$ | 727.0 | |
| $[M+4H]^{4+}$ | 545.5 | |

**Fig. S36**. Total ion chromatograms (TIC) of reduced and non-reduced **PBNOL-Cp45** digests.

Peaks corresponding to Cp45 are colored in black, with the integrated mass spectrum shown in the insets. The observed masses correspond to the expected fragment under reducing conditions, which is identical to that of PBL-Cp45. The corresponding peak under non-reducing conditions (which confirms the linker sequence and disulfide pairing) coeluted with residual peptide fragments from the IgG4-Fc, thus preventing accurate assignment from the TIC alone.

Extracted ion chromatogram

m/z 459.2
$[M+3H]^{3+}$

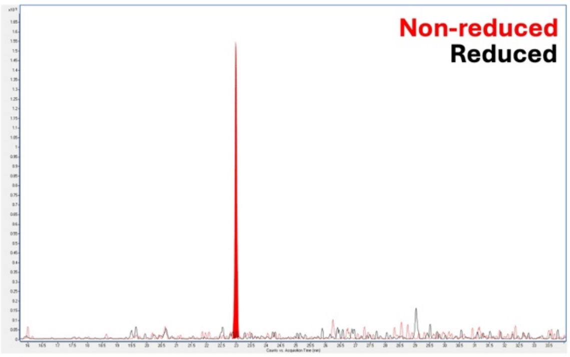


m/z 611.9
$[M+4H]^{4+}$

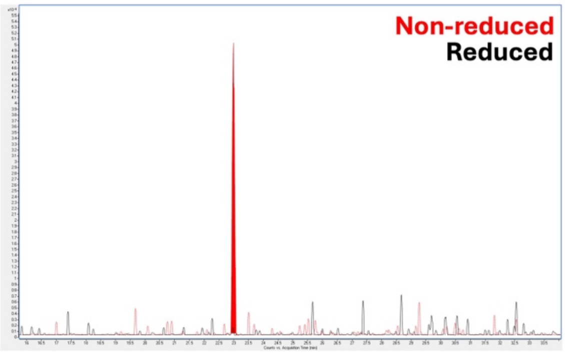


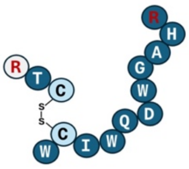


| | Calculated | Observed |
| --- | --- | --- |
| Exact mass | 1832.8 | |
| $[M+3H]^{3+}$ | 611.9 | |
| $[M+4H]^{4+}$ | 459.2 | |

**Fig. S37**. Extracted ion chromatogram (EIC) to confirm proper disulfide formation in **PBNOL-Cp45**.

The EIC is shown at two different m/z values, corresponding to calculated masses of the expected Cp45 fragment that contains the correct Cys2-Cys12 disulfide bond. The distinct peaks at equal retention time in both m/z EICs, and their observation only in the non-reduced sample confirms the correct cyclization of compstatin in the PBNOL-Cp45 construct.

#### VII. In-vitro complement inhibition by PBL-Cp45

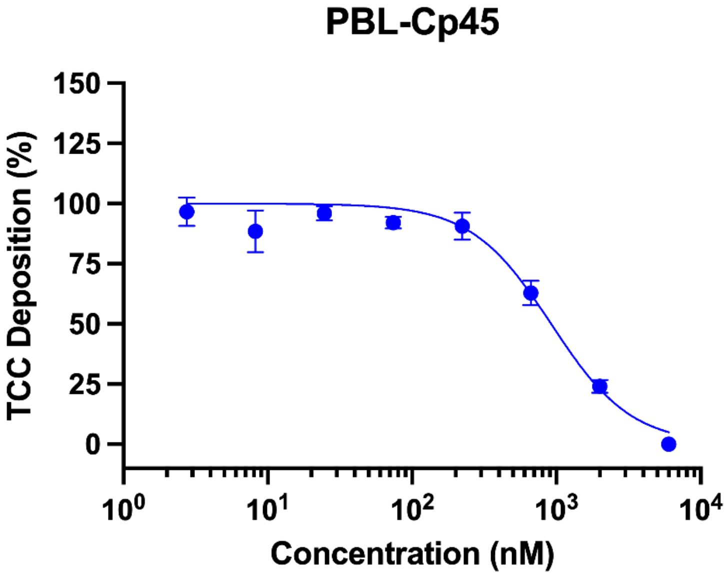


**Fig. S38**. Inhibition curve of PBL-Cp45 in classical pathway complement activation ELISA with 1% normal human serum.

### VIII. Binding experiments of peptibodies to solution C3b following capture on protein A/G coated chips

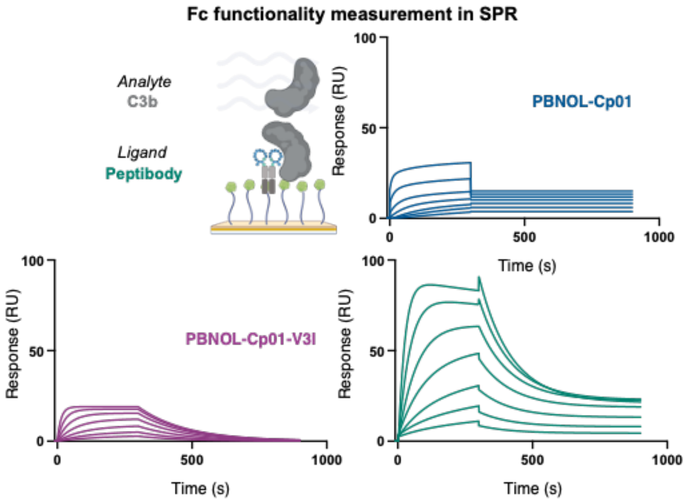



**Fig. S39**. Binding of PBNOL-Cp01, -Cp01-V3I and -Cp45 to solution C3b (7.75-500 nM), following their capture onto a protein A/G coated sensor chip.

### IV. Binding experiments of Cp45 peptibodies and controls against FcRn by SPR

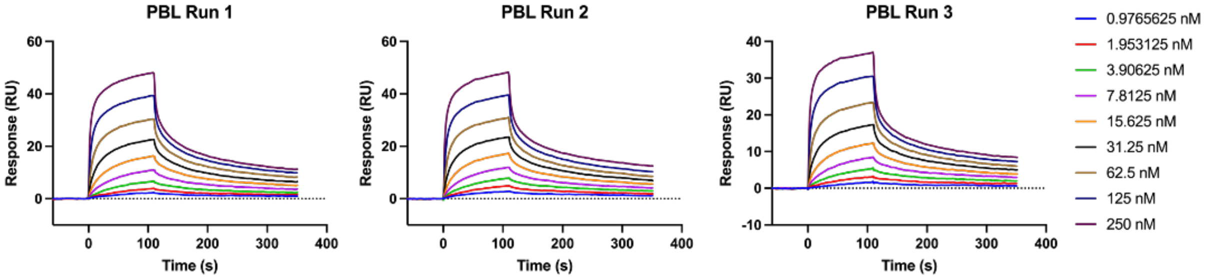


**Fig. S40**. Three independent repeats of multi-cycle kinetic SPR experiments of **PBL-Cp45** against immobilized FcRn, with serial two-fold dilutions of concentration (0.98-250 nM).

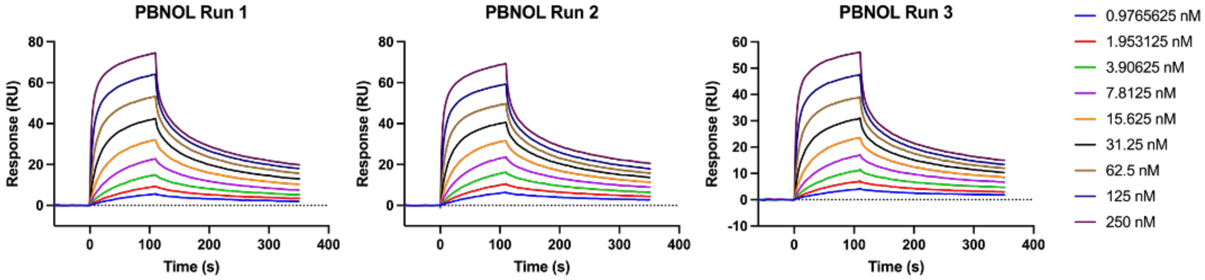


**Fig. S41**. Three independent repeats of multi-cycle kinetic SPR experiments of **PBNOL-Cp45** against immobilized FcRn, with serial two-fold dilutions of concentration (0.98-250 nM).

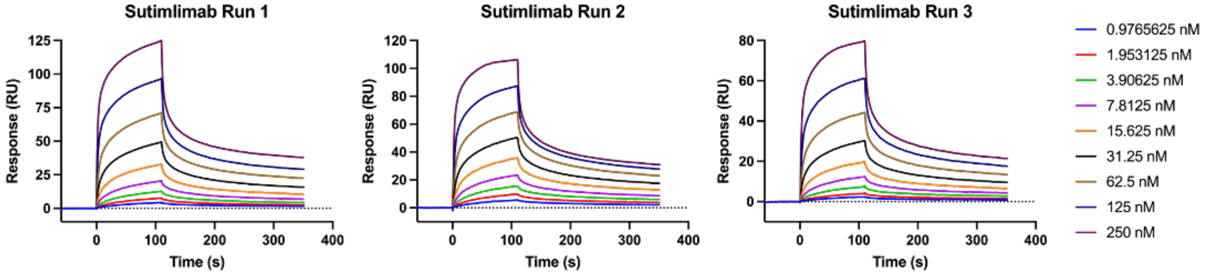


**Fig. S42**. Three independent repeats of multi-cycle kinetic SPR experiments of **sutimlimab** against immobilized FcRn, with serial two-fold dilutions of concentration (0.98-250 nM).

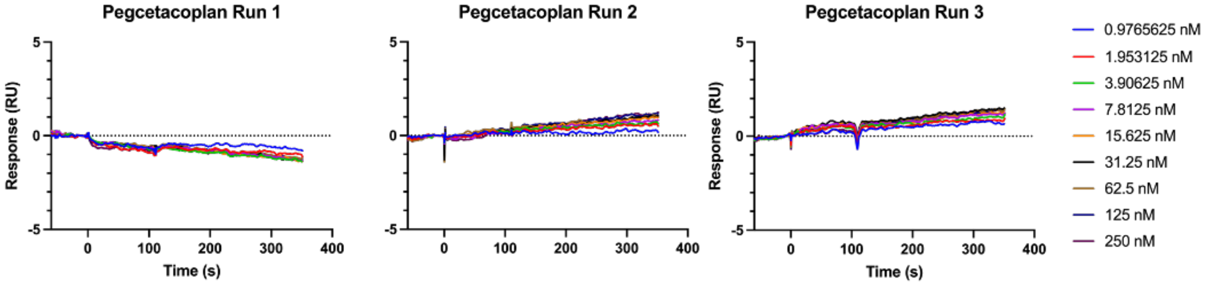


**Fig. S43**. Three independent repeats of multi-cycle kinetic SPR experiments of **pegcetacoplan** against immobilized FcRn, with serial two-fold dilutions of concentration (0.98-250 nM).

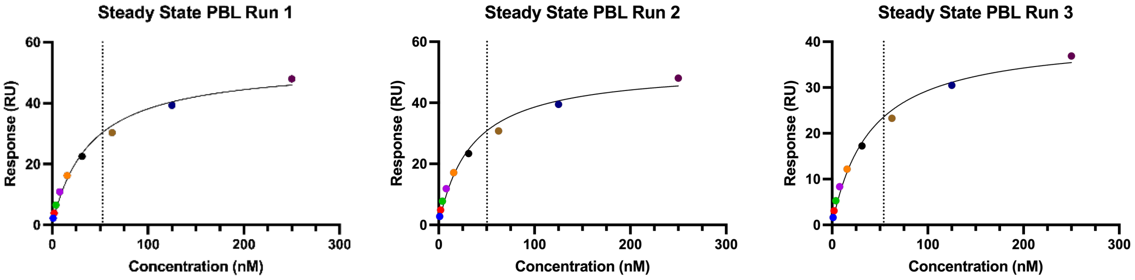


**Fig. S44**. Steady-state data curves for binding experiments of **PBL-Cp45** against immobilized FcRn.

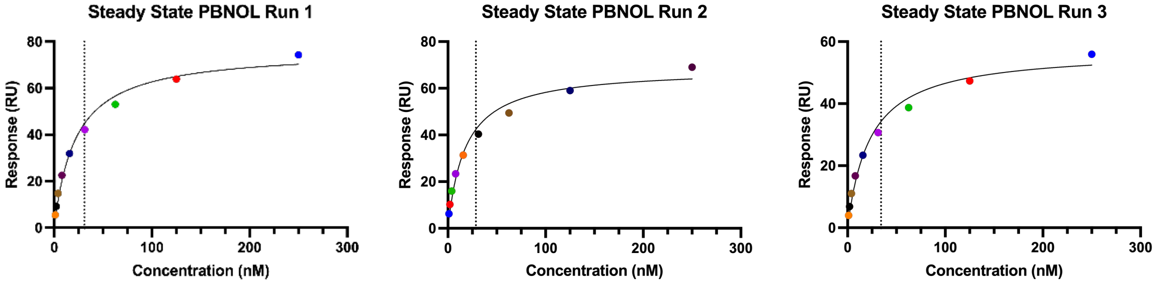


**Fig. S45**. Steady-state data curves for binding experiments of **PBNOL-Cp45** against immobilized FcRn.

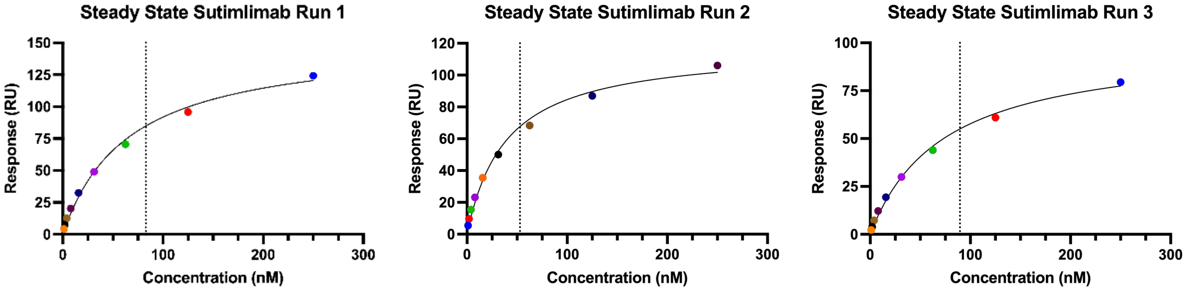


**Fig. S46**. Steady-state data curves for binding experiments of **sutimlimab** against immobilized FcRn.

### V. Supplementary materials and methods

#### Materials and instruments

Unless otherwise stated, chemicals and solvents were purchased from commercial suppliers (Sigma Aldrich, Fluorochem, ChemImpex, VWR, CombiBlocks, Roth and Fisher Scientific) and used without further purification. HPLC grade (>99.8%) dimethylformamide (DMF) was used for peptide synthunis. Preparative HPLC-MS was carried out using an Agilent 1260 Infinity II preparative HPLC system coupled to an on-line Agilent LC/MSD XT ESI+ module. Analytical HPLC was conducted using an Agilent 1100 system. All HPLC systems used UV analyte detection at 214 nm and 280 nm. Automated SPPS was performed using a Liberty Blue microwave peptide synthesizer (CEM corp.). Peptide lyophilization was carried out by flash freezing the sample in liquid $N_2$ and drying on a Christ Alpha 2-4 LDplus freeze-dryer. SPR experiments were conducted on a Biacore T200 instrument. ELISAs were analyzed by a Synergy HT plate reader. Flow cytometry experiments were conducted on a CytoFlex B4-R3-V0 (Beckman Coulter).

#### Peptide synthesis

##### Automated solid-phase peptide synthesis

Automated SPPS was utilized in the assembly of the compstatin analogs. Synthesis was conducted at 0.1 mmol scale using rink amide MBHA resin (0.71 mmol/g, Novabiochem). Fmoc-amino acid stock solutions were used at 0.2 M concentration, Oxyma at 1.0 M concentration and DIC at 0.5 M concentration. Reactions were stirred by $N_2$ bubbling for 2 seconds on, 3 seconds off.

Fmoc deprotection: 3 mL of piperazine (10% w/v) in NMP:EtOH (1:9) was delivered to the reaction vessel. Microwave heating proceeded as follows: 0 W 20 ± 5 °C for 5 s, 100 W 78 ± 2 °C for 20 s, 60 W 88 ± 2 °C for 10 s, 20 W 90 ± 1 °C for 60 s. The resin was then washed with DMF (4 x 4 mL).

Coupling cycle: Fmoc-amino acid (2.5 mL, 5 equiv.), Oxyma (0.25 mL, 5 equiv.) and DIC (0.5 mL, 5 equiv.) were delivered to the reaction vessel (final concentrations: Amino acid 125 mM, Oxyma 125 mM, DIC 125 mM). Microwave heating proceeded as follows: 15 W at 75 ± 2 °C for 15 s, 30 W at 90 ± 1 °C for 225 s. The resin was then washed once with DMF (4 mL).

Following assembly of the respective compstatin sequence (with the exception of Cp40 derivatives), the N-terminus of the peptide was acetylated in the peptide synthesizer by the addition of 6 mL of acetic anhydride (10% v/v) in DMF, followed by microwave heating: 40 W at 65 ± 5 °C for 35 s, 0 W at 65 ± 5 °C for 35 s, 40 W at 65 ± 5 °C for 35 s, 0 W at 65 ± 5 °C for 35 s. The resin was then washed five times with DMF (4 mL).

##### Peptide cleavage

The peptide resin was washed with DCM (4 x 4 mL) and allowed to air dry for 15 mins. Cleavage of the peptide from the solid support and deprotection of remaining side-chain protected groups was achieved by the addition of peptide cleavage cocktail (TFA:$H_2O$:DODT:TIS, 90:5:2.5:2.5) (1 mL per 20 μmol resin) and allowed to react for 1 h at room temperature. The TFA-cocktail containing the peptide was drained into a 50 mL centrifuge tube and concentrated under a stream of inert gas. The peptide was subsequently precipitated by the addition of ice-cold $Et_2O$ (40 mL), and the peptide was pelleted by centrifugation for 5 mins at 3500 RCF. The peptide was washed twice more with $Et_2O$ and collected by centrifugation, and finally dissolved in water/acetonitrile +0.1% TFA and lyophilized to yield the crude linear peptide.

##### Peptide cyclization

Crude compstatin peptide (approx. 0.1 mmol) was dissolved in 30% aqueous acetonitrile (100 mL) in a 250 mL round bottomed flask equipped with a magnetic stirrer bar. The pH was adjusted to approx. 8 using 5% v/v ammonium hydroxide, followed by the addition of hydrogen peroxide (0.3 mmol). The solution was stirred for 30 mins at room temperature, and reaction completion was confirmed by positive electrospray ionization mass spectrometry ($ESI^+$ MS). Then, the reaction was quenched by adjusting to pH 2-4 with trifluoroacetic acid and the solution lyophilized to yield the crude cyclic peptide.

##### Preparative HPLC-MS

Crude lyophilized cyclic peptides were dissolved in a minimum volume of water (+0.1 % TFA) and up to 30% v/v MeCN (+0.1% TFA). The samples were then passed through a 0.2 µM filter. 0.5-3.6 mL of sample was eluted with reversed mobile phase A (water + 0.1% TFA) and B (acetonitrile + 0.1% TFA) at 15 mL/min over a RP-C18 column (Waters Xselect CSH OBD, 19 x 250 mm, 130 Å, 5 µm) at room temperature. A gradient of A/B was applied over 24 minutes (generally, 25-45%) and analyte was detected using a UV detector at 214 nm and 280 nm, and identities confirmed by online ESI+ mass spectrometry. Sample fractions were collected using an automated fraction collector and the fractions containing the target peptide were combined and lyophilized. The purity of isolated peptides was determined by analytical HPLC as described in the experimental section.

#### Production of compstatin peptibodies

##### Cloning of Compstatin-Fc (IgG4) fusion constructs

Complementary strands of DNA encoding for the sequence of Cp01-V3I and Cp50 were ordered (Microsynth AG) and annealed according to the manufacturer’s instructions. Cloning into the pFUSE-hIgG4-Fc2 vector (InvivoGen) was done using restriction cloning with the enzymes EcoRI-HF and BglII (New England Biolabs). Restriction was done at 37°C for 1 hour, the gene fragments were then separated on a 1.5% agarose gel, fragments of the corresponding height were cut from the gel and purified using the NucleoSpin® Gel and PCR Clean-Up kit (Macherey-Nagel) according to the instructions of the manufacturer. The DNA fragment was ligated into the vector using T4 DNA Ligase (New England Biolabs). The ration insert:vector used was 3:1 and the ligation was left for 1 hour at room temperature. Ligated DNA was heat shocked into competent DH5alpha cells using chemically competent cells for 90 seconds at 42°C. After a growth period of 90 minutes, bacteria were spread on an agar plate containing Zeocin (invivogen; 50 µg/mL) and left to grow overnight at 37°C. Growing clones were expanded into LB medium with 50 µg/mL Zeocin and the DNA was extracted using a Miniprep Kit (Zymo Research, Promega) or a Midiprep Kit (Zymo Research). The gene sequences were confirmed by sanger sequencing (Microsynth AG). For peptibodies based on analogs Cp01, Cp01-I1W and Cp45, the already cloned plasmid of the analog Cp01-V3I was used as a template. Primers with mutations at the wished position that cover the restriction site of EcoRI, as well as a second primer after the Fc-region after the restriction site of NheI-HF (New England Biolabs) were used. A PCR was performed to introduce the mutation and amplify the mutated DNA using the iProofTM High-Fidelity DNA Polymerase (BioRad). Restriction enzymes EcoRI-HF and NheI-HF were used to do the restriction, ligation and heat shock transformation as described above.

##### Expression and purification

HEK293F FreeStyleTM cells (Gibco) were thawed and cultivated according to the manufacturer’s instructions in FreeStyle™ 293 Expression Medium (Gibco). The cells were transfected at a concentration of $1.05 \times 10^6$ cells/mL using polyethylenimine (PEI, Tocris) in a ratio DNA:PEI of 1:3. Per mL of cells transfected, 1 µg of DNA and 3 µg of PEI were diluted to a volume of 100 µL using FreeStyle™ 293 Expression Medium and left to incubate for 10 minutes at room temperature. Afterwards, the mixture was added to the cells while shaking and they were left to grow for 1 week at 37°C, 8% CO2 on a shaking platform (Infors HT) at 135 rpm. The peptibodies secreted to the medium were purified using HiTrap Protein A columns (Cytiva) on an ÄKTA FPLC system (Cytiva). As binding buffer, 20 mM Sodium Phosphate (pH = 7.4) was used, as elution buffer 0.1 M citric acid (pH = 3.4) was used. Buffer was exchanged to PBS after purification using 10kDa cut-off centrifugation tubes (Thermo Scientific). The purity was assessed using SDS-PAGE with a precast 4–20% Mini-PROTEAN® TGX Stain-Free™ Protein Gel (BioRad) with reducing and non-reducing sample buffers, activation of the gel was done with UV-light. Presence of the Fc-region was confirmed by western blot using an anti-human IgG (Fc) antibody coupled to HRP (Sigma-Aldrich) and developed with 1-Step™ Ultra TMB-Blotting Solution (ThermoFisher). Pictures were taken with a GelDoc XR+ (BioRad).

**Table S1**. complementary DNA-strands for cloning into the pFUSE-hIgG4-Fc2 vector.

| Peptibody | DNA-Sequences |
| --- | --- |
| **PBL Cp01-V3I** | 5’-GTA CCG GAA TTC GAT CTG CAT CTG GCA GGA TTG GGG AGC CCA CAG ATG TAC AGG CTC TGG CTC TGG AAG ATC TCG TTC G-3’ |
| | 5’-CGA ACG AGA TCT TCC AGA GCC AGA GCC TGT ACA TCT GTG GGC TCC CCA ATC CTG CCA GAT GCA GAT CGA ATT CCG GTA C-3’ |
| **PBNOL Cp01-V3I** | 5’-GTA CCG GAA TTC GAT CTG CAT CTG GCA GGA TTG GGG AGC CCA CAG ATG TAC AAG ATC TCG TTC G-3’ |
| | 5’-CGA ACG AGA TCT TGT ACA TCT GTG GGC TCC CCA ATC CTG CCA GAT GCA GAT CGA ATT CCG GTA C-3’ |
| **PBL Cp50** | 5’-GTA CCG GAA TTC GTA CAT CTG CAT CTG GCA GGA TTG GGG AGC CCA CCG GTG CAT CAA GAA GAA GGG CTC TGG CTC TGG AAG ATC TCG TTC G-3’ |
| | 5’-CGA ACG AGA TCT TCC AGA GCC AGA GCC CTT CTT CTT GAT GCA CCG GTG GGC TCC CCA ATC CTG CCA GAT GCA GAT GTA CGA ATT CCG GTA C-3’ |

**Table S2**. Primers used for site-directed mutagenesis

| Vector used for cloning → wished new variant | Primer sequence |
| --- | --- |
| **PBL/PBNOL Cp01-V3I → PBL/PBNOL Cp01** | 5’-GTC ACG AAT TCG ATC TGC GTG TGG CAG GAT TG-3’ |
| **PBL Cp01 → PBL-I1W** | 5’-GTC ACG AAT TCG TGG TGC GTG TGG CAG GAT TG-3’ |
| **PBL/PBNOL Cp01-V3I → PBL/PBNOL Cp45** | 5’-GTC ACG AAT TCG TGG TGC ATC TGG CAG GAT TGG-3’ |
| **Extension Primer Mutagenesis** | 5’-GCA ATT GTT GTT GTT AAC TTG TTT ATT GCA G-3’ |

### VI. Peptide structures and analytical data

## Cp01

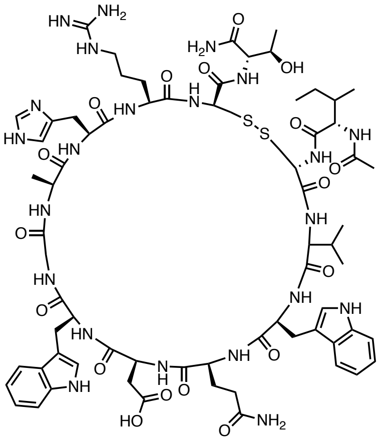


Exact Mass: 1612.70
Molecular Weight: 1613.84

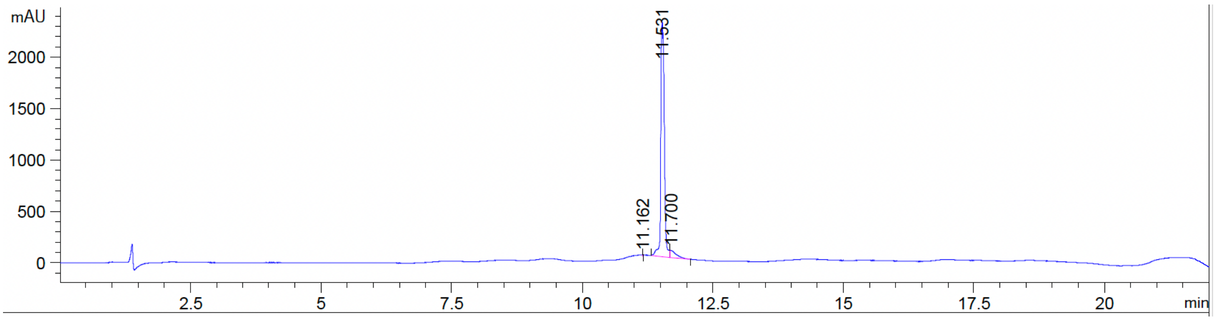


Chemical structure, calculated masses, HPLC chromatogram (214 nm) of isolated **Cp01**. Analytical HPLC purity: >95%,

# Cp01-I1W

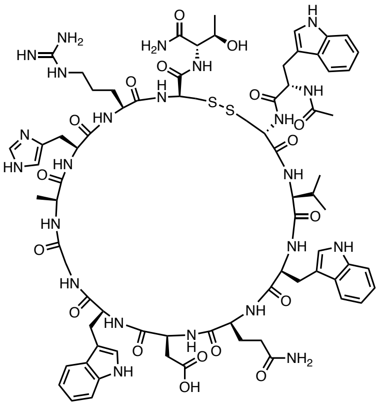


Exact Mass: 1685.70
Molecular Weight: 1686.89

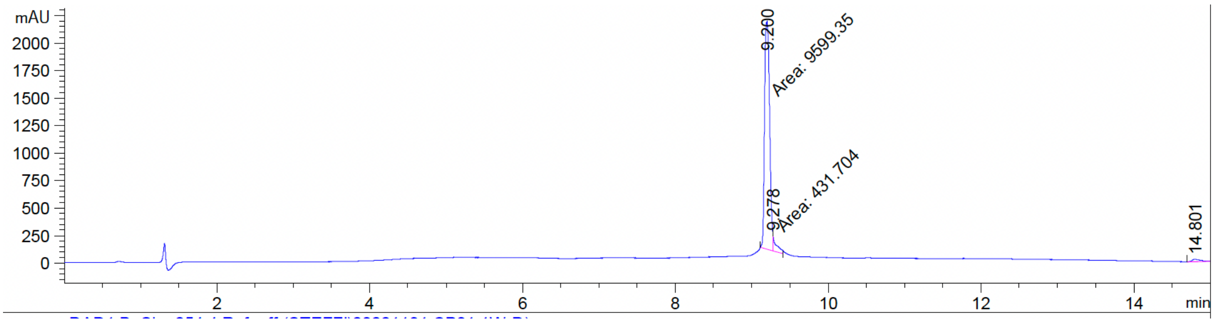


Chemical structure, calculated masses, HPLC chromatogram (214 nm) of isolated **Cp01-1W**. Analytical HPLC purity: >95%,

# Cp01-V3I

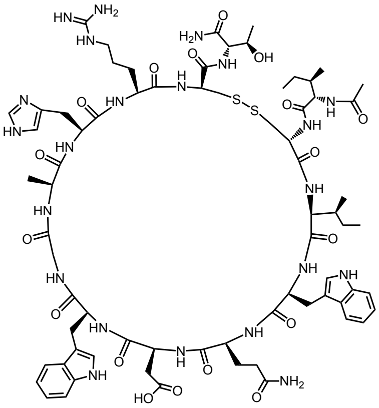


Exact Mass: 1626.72
Molecular Weight: 1627.86

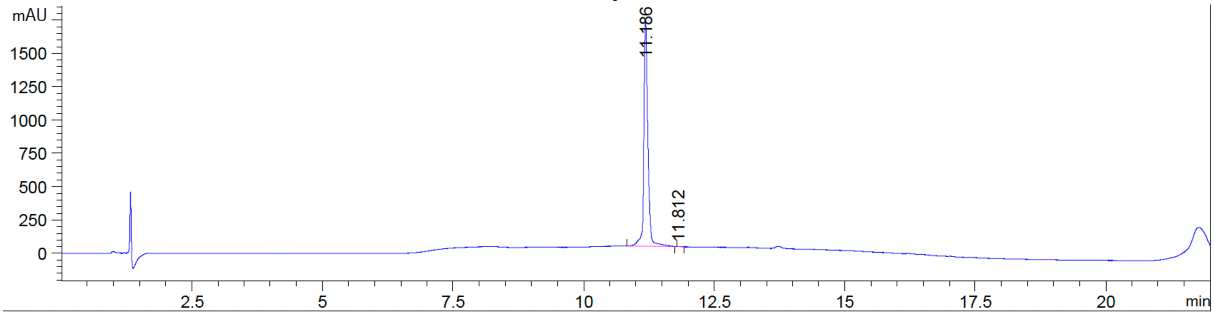


Chemical structure, calculated masses, HPLC chromatogram (214 nm) of isolated **Cp01-V3I**. Analytical HPLC purity: >95%,

# Cp45

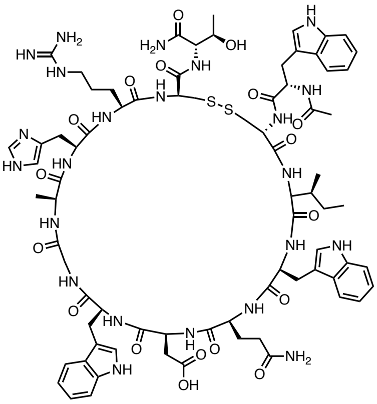


Exact Mass: 1699.71
Molecular Weight: 1700.92

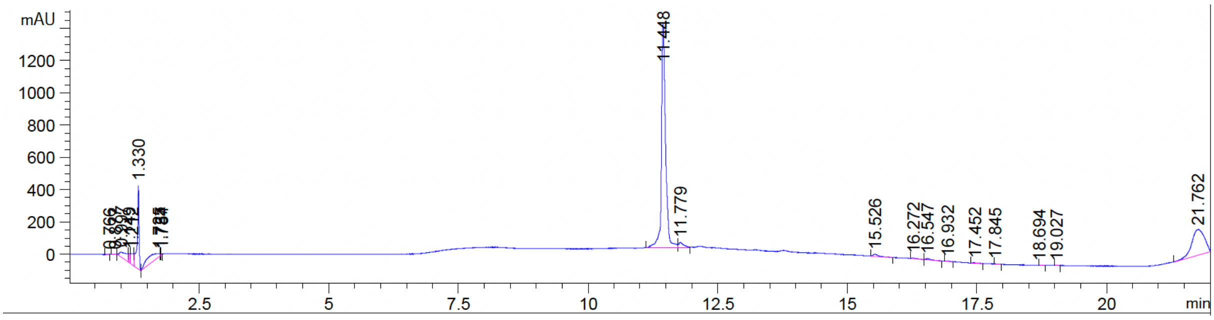


Chemical structure, calculated masses, HPLC chromatogram (214 nm) of isolated **Cp45**. Analytical HPLC purity: >95%,

# Cp50

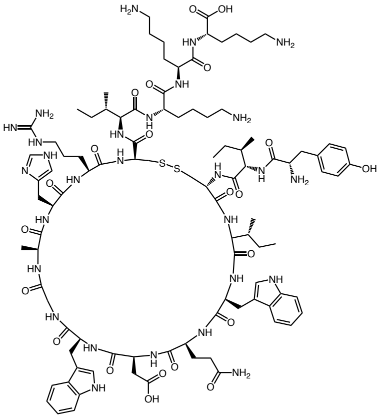


Exact Mass: 2145.08
Molecular Weight: 2146.57

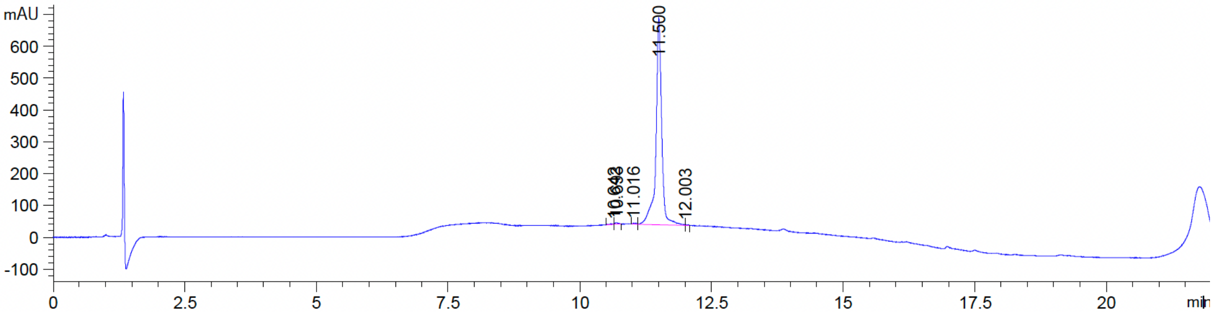


Chemical structure, calculated masses, HPLC chromatogram (214 nm) of isolated **Cp50**. Analytical HPLC purity: >95%,

# Cp40

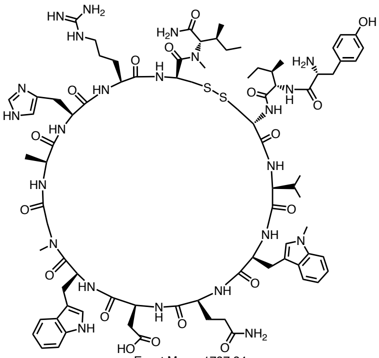


Exact Mass: 1787.84
Molecular Weight: 1789.11

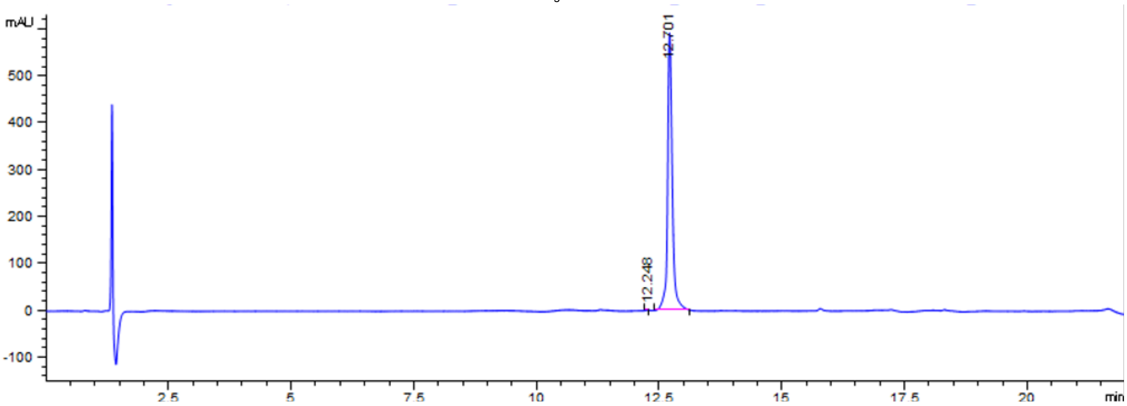


Chemical structure, calculated masses, HPLC chromatogram (214 nm) of isolated **Cp40**. Analytical HPLC purity: >95%,
